# Novel OSM-induced Ribosome Biogenesis promotes HER2-negative breast cancer progression through EMT and cytoskeletal reorganization

**DOI:** 10.64898/2026.12.03.770307

**Authors:** Maria Pou-Torres, Sierra E. Haile, Simion Dinca, Paul H. Davis, Laura Bond, Nilufar Ali, Richard S. Beard, Cheryl L. Jorcyk

**Author notes:** The authors declare no potential conflicts of interest.

## Abstract

Five-year survival for breast cancer patients with invasive ductal carcinoma plummets from 95% (non-metastatic) to 27%(metastatic). Knowing HER2 status is critical to determine the best therapeutic option and improve disease outcomes for breast cancer patients. Oncostatin M (OSM), is a proinflammatory cytokine that promotes an epithelial-mesenchymal transition (EMT) in HER2- breast cancer cells, however its role in HER2+ remains poorly understood. EMT is characterized by a gain of mesenchymal characteristics, and is accompanied by cytoskeletal remodeling and changes in cell mechanics that promote migration and invasion. Cells undergoing EMT have increased protein synthesis requirements, and to meet the energetic demands these cells suffer, they must accelerate ribosomal synthesis, a limiting step in translational capacity. Here we identify ribosome biogenesis (RiBi) as a previously unrecognized HER2-dependent arm of OSM signaling: OSM engages RNA polymerase I and III to increase rRNA synthesis and protein translation, supporting the EMT program in HER2- breast cancer cells. Transcriptomics analysis from breast cancer patient’s tissue, serum, and *in vitro* cell lines demonstrate the association between OSM and breast cancer survival in a HER2-dependent manner and reveal a new mechanism for OSM-promoted breast cancer progression in this patient subgroup. Unbiased analysis revealed an unexpected mechanism: the top OSM-induced processes in HER2- cells were all ribosomal RNA processing and ribosome biogenesis, and HER2- cells responded with roughly seven times more differentially expressed genes than HER2+ cells. *In vitro*, experimental studies show that OSM promotes migration and invasion in HER2- cells via loss of tight junction integrity (ZO-1, claudin-3), actin remodeling, and a ∼45% decrease in cell stiffness, and that this phenotypical change was facilitated by increasing ribosome biogenesis. This novel association was also observed *in vivo* with increased tumor volumes and ribosome biogenesis markers in the OSM-overexpressing group. To our knowledge, this is the first study to link an inflammatory cytokine OSM to RNA pol-driven RiBi and increased translation, and to show that OSM alters tumor-cell mechanics. Overall these findings define an OSM-RiBi-EMT axis operating in HER2- BC and suggest that these patients are most likely to benefit from anti-OSM/OSMR therapy.

**Significance:** Oncostatin M, an inflammatory cytokine, reprograms ribosome biogenesis and cell mechanics in HER2-negative breast cancer, revealing an OSM-ribosome biogenesis-EMT axis that is largely absent in HER2 positive cells and a candidate therapeutic vulnerability in this subtype.

**Graphical Abstract:** In HER2- BC cells, inflammatory conditions like high OSM values will induce an increase in RNA polymerase I and III activity, which will lead to both increased core protein subunit rRNA precursor transcription. RNA polymerase I is responsible for 45S rRNA transcription, and RNA polymerase III, for 5S rRNA and other tRNAs needed for translation. The 45S-rRNA precursor contains the 18S, 5.8S, and 28S rRNA subunits, and these will be part of the large and small ribosomal subunits, together with the 5S rRNA. An increase in the transcription of these subunits will result in an increase in ribosomal assembly and overall increased protein synthesis. Increased RiBi and protein synthesis are needed for cell growth and cancer progression and have also been associated with EMT and worse cancer outcomes.

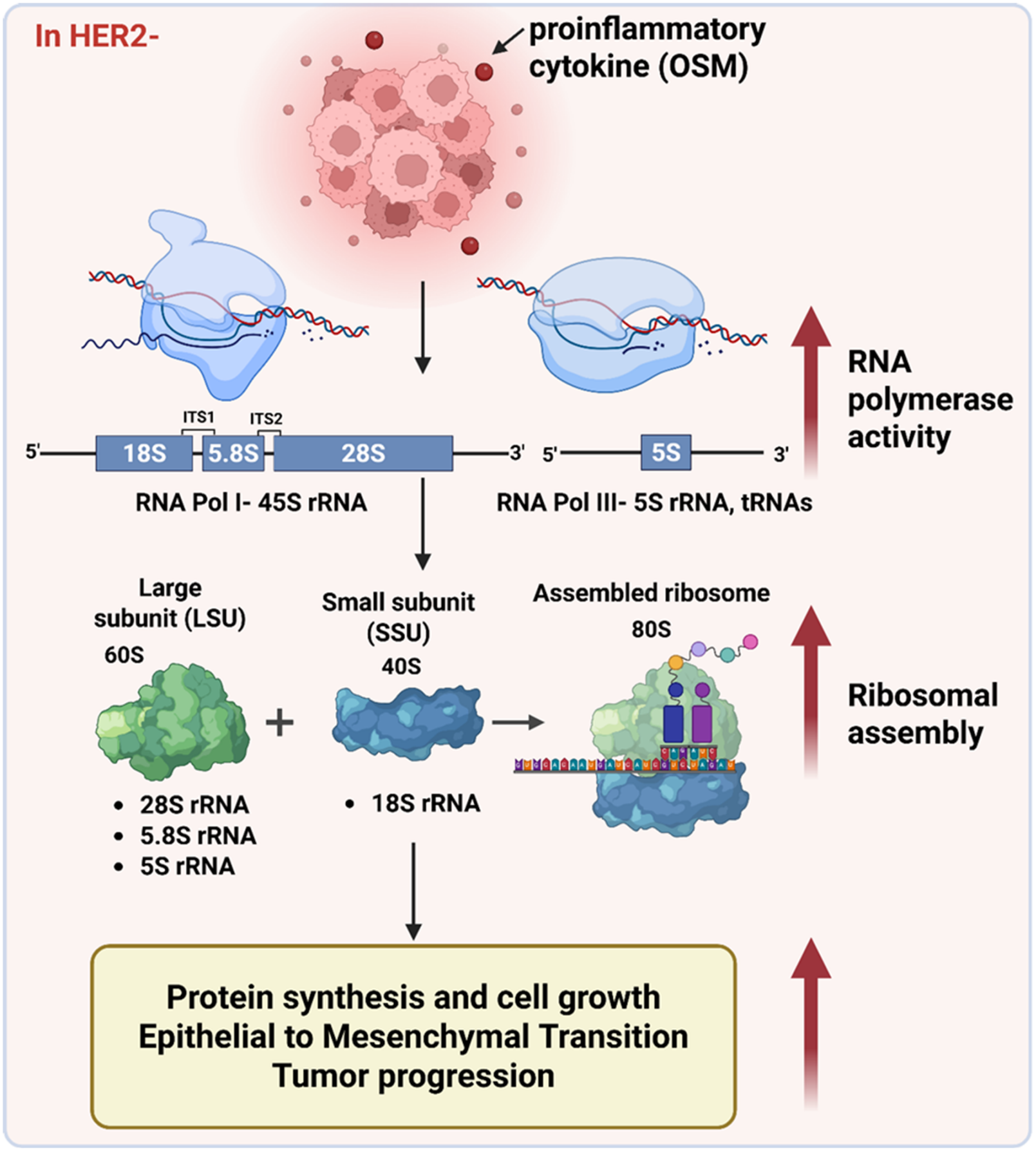

## Introduction

Invasive ductal carcinoma (IDC) is the most commonly diagnosed form of breast cancer in women. Breast cancer five-year survival drops from 97% to 27% if the tumor is diagnosed after metastasis has occurred^1^; therefore, it is critical to understand the mechanisms that promote metastasis. IDC patients are commonly classified based on the presence or absence of hormone receptors (estrogen and progesterone) and the human epidermal growth factor receptor 2 (HER2). Understanding the molecular mechanism of the different subtypes is important to determine the best treatment option and improve disease outcomes.

Inflammation is a key contributor to tumor progression. Numerous clinical and molecular studies explore the connection between receptor status (ER, PR, and HER2) and inflammatory signaling pathways such as NFk**β** pathway; however, the precise contribution of distinct inflammatory cytokine families within specific hormone-defined breast cancer subtypes remains largely incomplete. Inflammatory cytokines produced within the tumor microenvironment (TME), including those from the IL-6 family like oncostatin M (OSM), act as mediators between immune cells and cancer cells. OSM is secreted primarily by activated macrophages and neutrophils^2–5^, and its binding to the OSMR (a heterodimer of gp130 and OSMR**β**) activates signaling pathways MAPK, PI3K, STAT3 and stimulate tumor progression^6–10^. OSM is thought to promote metastasis by stimulating epithelial to mesenchymal transition (EMT), leading to increased motility and invasive potential^8,11,12^. Central to this OSM-induced transition is the downregulation of junctional proteins like claudins and occludins in tight junctions, and cadherins in adherent junctions, and a reorganization of the actin cytoskeleton, which facilitates the adaptation of cancer cells to the dynamic remodelling of the extracellular matrix^9,12–14^.

The disruption of cell-cell junction integrity led to the breakdown of barrier function, increased permeability, and redistribution of mechanical forces within and between cells^15,16^. Biomechanically, EMT progression is associated with increased cellular elasticity^17–19^, accompanied by increased migratory structures like lamellipodia, an attribute that facilitates cell migration and tissue invasion^20–24^. Tumor cells undergoing EMT become more deformable, and this mechanical plasticity is now recognized as a marker of malignancy in several cancer types, including breast cancer^18,19,25^. This study is the first one to demonstrate that OSM directly impacts the mechanical properties of tumor cells, and highlights its role in HER2- breast cancer.

EMT is not only a morphological and structural transition, as it requires enhanced translational capacity^26,27^. Cells undergoing EMT must produce an entirely new set of proteins, adhesion molecules, matrix-degrading enzymes ^28,29^. Therefore, progression within the EMT program demands robust protein synthesis. Meeting this demand depends on ribosome biogenesis, the limiting step of translational capacity in the cells^30–34^. Increasing evidence suggests a close link between inflammation and ribosome biogenesis. How an inflammatory cytokine such as OSM might meet this translational demand, and whether it does so differently in HER2+ and HER2- tumors, is unknown.

Hyperactivation of ribosome biogenesis (RiBi) in cancer is often driven by oncogenes such as c-*MYC*, which enhances rRNA transcription by binding directly to RNA polymerase I promoter^32,35–37^. Other signaling pathways like the MAPK cascade also promote ribosomal gene expression and increased RNA polymerase activity. Conversely, tumor suppressors like *p53* serve as key brakes on this process, directly influencing the activity of RNA pol I, II, and III^31,35,38,39^. Deficiency of p53 function deregulates RiBi and allows uncontrolled cell growth. While our lab and others have shown that OSM modulates some of these same signaling axes, like promoting c-MYC^40^ and ERK^11,41,42^ upregulation while suppressing p53^43^, to our knowledge this study is the first one to link OSM and ribosome biogenesis in any context. This is notable because STAT3, the canonical effector of OSM receptor signaling, was recently shown to promote RNA pol III-directed transcription in other cancers^44^. Whether cytokine-STAT3 signaling engages the ribosome biogenesis machinery in BC and whether it depends on HER2 status has not been tested before.

Notably, approximately 30% of breast tumors overexpress HER2 (HER2+), a phenotype characterized by having a worse prognosis compared to HER2-negative (HER2–) cases^45–47^. These cells show increased growth rate, therefore, they must also show enhanced protein synthesis to meet the enhanced energetic demand^48^. Moreover, HER2+ cancer cells present hybrid epithelial and mesenchymal properties, with decreased cell-cell adhesion^15,16^, facilitating migration and invasion of tumor cells and possibly limiting the additional impact of OSM. In contrast, HER2- IDC cells, tend to retain stronger epithelial characteristics, may be more susceptible to OSM-mediated junctional disruption, EMT induction, and cytoskeletal remodelling than HER2+ cells.

While OSM has been extensively studied as a regulator of inflammatory signaling and EMT, its influence on the biomechanical and biosynthetic adaptations that accompany metastatic progression remain unknown. In particular, whether OSM contributes to altered cellular mechanics and protein synthesis pathways, two emerging hallmarks of aggressive cancer behavior, has not been previously investigated. Addressing these knowledge gaps may provide new insight into how inflammatory signals via OSM drive metastatic competency in BC. To our knowledge this is the first study that demonstrates that OSM promotes HER2- BC progression through a dual mechanism. First, OSM induces EMT-associated junctional disruption, actin cytoskeletal remodeling, and mechanical softening of tumor cells, identifying a previously unrecognized role for OSM in regulating cancer cell biomechanics and ECM remodeling. Second, we showed that OSM stimulates ribosome biogenesis, linking inflammatory cytokine signaling to enhanced translational capacity. Together, these findings establish OSM as a central coordinator of mechanical and biosynthetic reprogramming during breast cancer progression and reveal a novel connection between inflammation, mechanobiology, and translational control that may be particularly relevant in HER2− breast cancer. Importantly, these responses are largely restricted to HER2- cells, consistent with the HER2-dependent association between OSM and patient survival, and identify HER2- breast cancer as the setting in which an OSM-ribosome biogenesis axis operates.

## Materials and Methods

### Cells and cell culture

Human breast cancer cell lines were purchased from the American Type Culture Collection (ATCC; Manassas, VA). Luminal A cells MCF7, T47D (ER+, PR+, HER2−), Luminal B cells BT474, ZR-75-30 (ER+, PR+, HER2+), HER2-enriched SKBR3, UACC893 (ER-, PR-, HER2+), and Triple Negative Breast Cancer MDA-MB-231 (ER-, PR-, HER2−) were cultured in RPMI1460, and MDA-MB-468 were cultured in DMEM. All media was supplemented with 10% Fetal Clone III (Thermo Fisher; Waltham, MA) and 1% penicillin/streptomycin (Genesee Scientific). Cells were cultivated in T-75 flasks in 37C and 5% CO2 until 70% confluency was reached before plating for experiments. Cells were treated with recombinant human OSM (25ng/mL) (Peprotech Inc; Rocky Hill, NJ) for different times as indicated in the figures.

### Reagents and inhibitors

RNA polymerase III inhibitor ML-60218 (MedChem Express; Monmouth Junction, NJ) inhibits RNA Pol III-dependent transcription by blocking tRNA and 5S rRNA gene transcription. ML-60218 was diluted in DMSO (supplied by the company) to a 10 mM stock concentration, aliquoted, and stored in -80°C. Cells were treated with ML-60218 only or co-treatment with 25 ng/mL of OSM in freshly added RPMI-1460 media for 24 and 48 hours.

### Immunoblot Assay

For protein expression analysis, cells were lysed with RIPA buffer, supplemented with 100x Halt™ Phosphatase and Protease Inhibitor Cocktail (Thermo Fisher Scientific; Waltham, MA) and protein concentration was determined using Pierce™ BCA Protein Assay Kit (Thermo Fisher Scientific; Waltham, MA). 10-20 μg of total protein was loaded per well. Proteins were separated using Tris-Glycine SDS-PAGE gels and transferred onto 0.45 ųm nitrocellulose membranes (Thermo Scientific). Membranes were blocked with TBS blocking buffer (LiCor Biosciences) for an hour before adding primary antibodies. The following antibodies were used: OSMR**β** (1:200; #CATsc-271695, Santa Cruz Biotech, Dallas, TX), HER2 (1:1000; #4290, Cell Signaling Technology, Danvers, MA), p42/p44 (1:2000; # 4370, Cell Signaling Technology, Danvers, MA), **β**-Actin (1:1000; # 4970, Cell Signaling Technology, Danvers, MA), p-STAT3(1:1000; #9145, Cell Signaling Technology, Danvers, MA), p-AKT (1:1000; #4060, Cell Signaling Technology, Danvers, MA), claudin3 (1:1000; # 34-1700, Thermo Fisher, Waltham, MA), E-cadherin (1:1000; #3195, Cell Signaling Technology, Danvers, MA). Protein expression was normalized against GAPDH or beta-actin expression, and compared against non-treated controls.

### Real-Time Quantitative Reverse Transcription-Polymerase Chain Reaction (qRT-PCR) and sequencing

RNA extraction from treated cell cultures was performed using RNA STAT-60 (Tel-Test, Inc.; Friendswood, TX) RNA concentrations were analyzed using a Nanodrop 2000 (Thermo Scientific; Waltham, MA) and RNA quality with the agarose bleach gel protocol. Synthesis of cDNA was prepared using High-Capacity cDNA Reverse Transcription Kit (Thermo Scientific, Waltham, MA) and 1mg of sample mRNA. Samples were run in duplicate in Roche LightCycler 96 and Relative expression levels were calculated using the ΔΔCq method, normalizing to GAPDH gene. The primer sequences can be found in the supplemental material. Bulk RNA sequencing was done to determine differential gene expression in response to OSM treatment (25 ng/mL). RNAs from 7 breast cancer cell lines were extracted as described and samples were processed and sequenced by Novogene (Beijing, China) using Illumina NovaSeq PE150 platform. Sequences are available in *Table S2.* The data discussed in this publication have been deposited in NCBI’s Gene Expression Omnibus and are accessible through GEO Series accession number **GSE346987** (nih.gov).

### BrU Incorporation Assay for Analysis of Nascent RNA Synthesis

Bromo Uridine was used to evaluate the RNA synthesis rate in breast cancer cells treated with or without OSM for 12 hours. To do so, BrU (10 uM) was added directly into the culture medium 3 hours before cell fixation. Then, we followed the immunofluorescence method described below and levels of incorporated BrU were assessed with BrdU antibody (#B35130) using a Zeiss LSM900 confocal microscope with a 42x magnification objective. BrU incorporation was quantified using the total cell corrected fluorescence (CTCF) equation using Image J. At least 60 cells per condition were analyzed across three independent experiments.

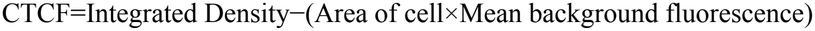

### SUnSET Assay for Measurement of Translation Rates *in vitro*

Global protein synthesis was quantified following the SUnSET assay as described by Piecyk et al. (2024). In short, Following 12 hours of treatment, puromycin (5 μg/mL) was added directly to the culture media 15 minutes prior to lysate collection. After incubation, cells were lysed with RIPA buffer and whole cell lysates were separated via western blot (SDS-PAGE) on a 10% resolving gel as described above. Then, proteins were transferred into nitrocellulose membranes and blocked with 5% non-fat milk in TBS-T for an hour. Detection of puromycylated proteins was performed using a mouse monoclonal anti-puromycin antibody (Merck Millipore) diluted 1:10,000 in TBS.

### Fluorescence Microscopy

MCF7, T47D, SKBR3, and BT474 cells were cultured in 35 mm dishes containing glass slides (MatTek, Ashland, MA) and left to adhere overnight. Cells were treated with OSM (25ng/mL) containing media or with regular RMPI-1640 media as a control for 12, 24, or 48 hours. After incubation, cells were fixed for 10 minutes with 4% Formaldehyde at room temperature and washed with PBS before adding permeabilization solution (0.3% Triton-X in PBS) for 15 minutes. Fixed cells were blocked with 1% BSA for 30 minutes. After 3 × 5-minute PBS washes, cells were stained for target proteins like ZO-1, Claudin-3, and F-actin (Thermo Fisher Scientific, Waltham, MA) according to recommended instructions (**Table S2.3**). Immunofluorescent images were captured by a Zeiss LSM900 (Oberkochen, Germany) confocal microscope.

### Scratch Wound Healing Assay

Cell migration was evaluated using a scratch wound healing assay. 450,000 cells (MCF7 and SKBR3) were seeded in 6-well plates and left to adhere overnight until at least 90% confluent. The following day, a uniform scratch was introduced across the center of each well using a sterile 1000 μL pipette tip and washed with PBS twice. Fresh medium was then added containing one of the following treatments: a) Vehicle control: RPMI only, b) OSM: 25 ng/mL, c) ML-60218 (RNA Pol III inhibitor): 27 μM, d) Combination: 25 ng/mL OSM + 27 μM ML-60218. Images were acquired at 0, 24, and 48 hours post-scratch using an EVOS FL microscope at 4× magnification. Cell migration rate (%) was calculated as the percentage of wound area covered by the migrating cells to the total wound area (T0) using Image J.

### Transwell invasion assay

A density of 50,000 cells/well was allocated to the upper space of the Transwell inserts (VWR, West Chester, PA). The inserts were coated with 50 μL of diluted Matrigel (1:5; # 356234 Corning Inc.; Corning, NY) in serum-free RPMI-1460 media and let solidify for 30 minutes at 37°C before addition of the MCF7 and SKBR3 cells. The lower space of the well was filled with 500 μL of serum-containing RPMI-1640 media as a chemoattractant. The cells were treated with 25 ng/mL of OSM in serum-free media or left untreated as a control and cultivated for 16 hours. Following the incubation period, the cells remaining on top of the inserts were removed by gently swabbing using a cotton-tip applicator. To visualize migrated cells, cells were fixed with 100% methanol for 5 minutes at 4°C and stained with Nucblue. The number of nuclei was counted using an EVOS FL at 20X magnification and compared to the control condition. 20 images were taken per condition in three independent experiments.

### Electric Cell-Substrate Impedance Sensing (ECIS) Wound Healing Assay

Barrier function and migration were monitored in real life using the Electric Cell–Substrate Impedance Sensing (ECIS) wound healing assay (Applied BioPhysics, Troy, NY). 150,000 MCF7 or SKBR3 cells were seeded into ECIS 8W10E+ electrode arrays and grown under standard culture conditions (37 °C, 5% CO₂) overnight or until reaching full confluency. The next day, treatment was applied by replacing the media with fresh RPMI-1640 media containing: a) Vehicle control, b) OSM (25 ng/mL), c) ML60218 (27 μM), or d) OSM + ML60218 combination. Electrical wounding was performed 30 minutes after treatment using a high-voltage pulse (60 kHz, 5000 µA for 20 seconds) to kill the cells directly above the electrodes, after which migration and recovery were monitored via impedance restoration over time. Impedance was recorded over 48 hours. Then cells were fixed with 4% paraformaldehyde for 15 minutes at room temperature and immunostained as indicated in fluorescent microscopy section to assess tight junction protein expression (ZO-1, Claudin-3, and F-actin). Images were taken using a Leica Stellaris 5 (Leica Microsystems, Wetzlar, Germany) microscope with a 40x objective.

### Atomic Force Microscopy (AFM)

AFM cantilever-based nanoindentation measurements to determine the Young’s modulus of live, confluent MCF7 and SKBR3 cells were performed using a modified protocol based on Enrriques et al. (2022)^49^. Data were acquired with a Bruker Dimension FastScan Bio AFM equipped with a 64-bit NanoScope V controller, using the soft silicon nitride cantilever D of an MLCT-SPH-5UM-DC probe with a 5 µm radius hemispherical tip (Bruker, Camarillo, CA). Probes were factory calibrated via laser Doppler vibrometer, with the D cantilevers used here typically exhibiting a measured spring constant of ∼0.02 N/m (nominal spring constant of 0.035 N/m). Likewise, the actual radius of curvature of each AFM probe tip (typically 4.9 µm) was measured via scanning electron microscopy and used in determining the Young’s modulus from the force-displacement curves. Cells were seeded to 70% confluency on 60 mm Petri dishes previously coated with poly-L-lysine to enhance cell adhesion and left to adhere overnight. Cells were either left untreated or treated with 25 ng/mL OSM in sterile filtered RPMI-1640 media for 24 hours before data acquisition, and kept in cultured medium throughout the acquisition of force-distance curves. All nanoindentation experiments were conducted at room temperature, within 1 hour of removing the cell-containing Petri dish from a 37 °C incubator. The deflection sensitivity of each AFM probe cantilever used was measured by indenting in the culture medium on a bare (cell-free) area of the hard (*E* ≈ 2-3 GPa) plastic Petri dish immediately prior to cell nanoindentation experiments. For each condition, at least 20 force curves were collected per cell, with 5–10 cells measured per replicate, and ≥3 biological replicates performed. 1 µm indentation ramps were performed at a 1 Hz rate (i.e., Z velocity of 2 µm/s), and curves exhibiting insufficient contact (indentation depth < ∼300 nm) were excluded from subsequent fitting. Young’s modulus, in kPa, was obtained from the contact portion of the approach force curves by processing with AtomicJ 2.3.1 software^50^ using the Derjaguin-Muller-Toporov (DMT) model^51^ and assuming a Poisson ratio of ν = 0.3 for the cells. The baseline (out-of-contact) portion of each curve was fit to a second order polynomial to account for any curvature, while the contact point was treated as a fit parameter and determined using a classical golden ratio search. Individual curves were batch fit, with the resultant fits visually inspected to confirm baseline flatness and appropriate contact point determination by the fitting algorithm. Poorly fit curves (R^2^ <0.9) were excluded from the analysis, after which the resultant moduli were averaged to yield per-cell elastic moduli.

### RNAi Transfections

ZO-1 (TJP1) knockdown in MCF7 cells was done following the manufacturer’s instructions (Thermo Fisher, Waltham, MA). The cells were plated in 6-well plates for total RNA extraction and AFM analysis and in 24-well plates for the immunofluorescence protocol. The cells were treated with 5 nM of siTJP1, with siRNA ID #s14157, which was designed using the Silencer® Select Tool from Thermo Fisher (Waltham, MA) with the appropriate amounts of RNAiMAX lipofectamine reagent from Thermo Fisher (Waltham, MA), according to the manufacturer’s instructions. All subsequent experiments were performed 48 hours post-transfection. For treatment controls, cells were additionally exposed to 25 ng/mL OSM for 24 hours. MCF7 cells treated with the same amount of RNAiMax only, without siRNA, were used as a control.

### Animal Usage

All animal use was approved by Boise State University Institutional Animal Care and Use Committees (IACUC) guidelines. Eight-week-old athymic nu/nu mice were purchased from Jackson Laboratory and quarantined for six days. OSM overexpressing cells (MCF7-Luc-flOSM) and control (MCF7-Luc-EV) were grown to 70-75% confluency and cells were concentrated to 4.0 x 10^7^ cells/mL in PBS containing serum-free RPMI-1640, and 25 μL of cell suspension iced with 25 uL Matrigel (corning #356234) was injected into the 4th mammary fat pad, resulting in 2.0 x 10^6^ cells/injection. Mice were also injected 1x biweekly with D-luciferin (Perkin Elmer; 122799-5) for bioluminescence detection, and 3x weekly caliper measurements were taken for tumor growth. Animals were sacrificed after they reached one of the experimental endpoints and tumor images were taken to evaluate tumor volume ex vivo, tumor tissue was snap frozen and RNA was isolated to perform q-RTPCR as described above and compare to the in vitro results. All animal experiments were approved and performed in accordance with Boise State University Institutional Animal Care and Use Committees (IACUC) guidelines.

### Statistical Analysis

Per-cell-line differential gene expression was conducted with DESeq2^52^ in R. The comparison of OSM treatment was conducted separately by HER2-status with lmerSeq^53^ using cell line as the random effect. Differentially expressed genes (DEGs) were defined as having FDR-adjusted p-values<0.05. Over-representation analysis was conducted with clusterProfiler^54^ using GO Biological Process with term-level FDR p-values < 0.05. More detailed methods are described in Supplementary Methods and Results. All other experimental data were analyzed with at least 3 biological replicates. Data are presented as mean ± SD. Statistical significance was determined using Student’s t-test, One-way ANOVA, Two-way ANOVA, and Log Rank test in GraphPad Prism 10.0, with p < 0.05 considered significant. Significance is denoted as: n.s. (not significant), p>0.05, * p<0.05, ** p<0.01, *** p<0.001 and **** p<0.0001.

## Results

### 1. OSM is associated with worse breast cancer survival in a HER2-dependent manner

Using the Curtis dataset obtained from Oncomine^TM^, we demonstrated an association between high levels of tumor-associated OSM expression with decreased breast cancer patient survival in HER2- (p<0.001), but not in HER2+ patients (**Fig. 1A, B**). These data extend our earlier findings that tumor co-expression of OSM and VEGF predict poor survival in HER2- but not in HER2+ IDC (Tawara et al, 2019)^55^. We now show that OSM alone is enough to predict poor survival in HER2- but not in HER2+ patients. IDC patient serum samples were analyzed and found to have higher levels of OSM protein compared to sera from individuals without malignancies (**Fig. 1C)**. IDC patients had 3.8-fold higher OSM serum levels compared to healthy volunteers, while patients with metastatic breast cancer had 4.9-fold higher OSM serum levels by ELISA (**Fig. 1C**; previously published^55^). Further examination of the samples based on HER2 status showed that 38.5% of HER2- non-metastatic breast cancer patients had high OSM serum levels, while only 3.2% of matching HER2+ samples did. This means that for every 100 non-metastatic breast cancer patients that have high levels of OSM in their serum, 92 would be HER2- and only 8 would be HER2+ (**Fig. 1D**), thus strengthening our hypothesized link between OSM and HER2- status. Two breast cancer cell lines from each of the four major molecular IDC subtypes were investigated for HER2 and OSMR**β** expression (**Table S1**) to elucidate which breast cancer patient subtypes would respond to OSM and potentially benefit from an anti-OSM/OSMR therapeutic. HER2 status was confirmed by western blot analysis for all cell lines, and as expected, SKBR3, BT474, UACC 893, and ZR7530 expressed high levels of HER2, while MCF7, T47D, MDA-MB-231, and MDA-MB-468 cells expressed low to no HER2 (**Fig. 1E**). Furthermore, OSM treatment for 48 hours did not result in a change in HER2 levels (**Fig. 1E, F**), suggesting that OSM does not affect HER2 expression directly. To confirm that all breast cancer cell lines in the panel have the potential to respond to OSM treatment (25 ng/mL, 48 hours), OSMR**β** was investigated by western blot analysis. All cell lines expressed OSMR**β**, though to various levels (**Fig. 1E, G**). As confirmation that the OSMR is active, OSM treatment (12 hours) induced SOCS3 expression^41,56^, an OSM target gene, in all cell lines by RNA-Seq data and qRT-PCR (**Fig. S1A, B**), and OSM and SOCS3 correlate (**Fig. S1C**). Together, these results demonstrate that all cell lines used show an active OSMR receptor and respond to OSM stimulation.

**Figure 1.**
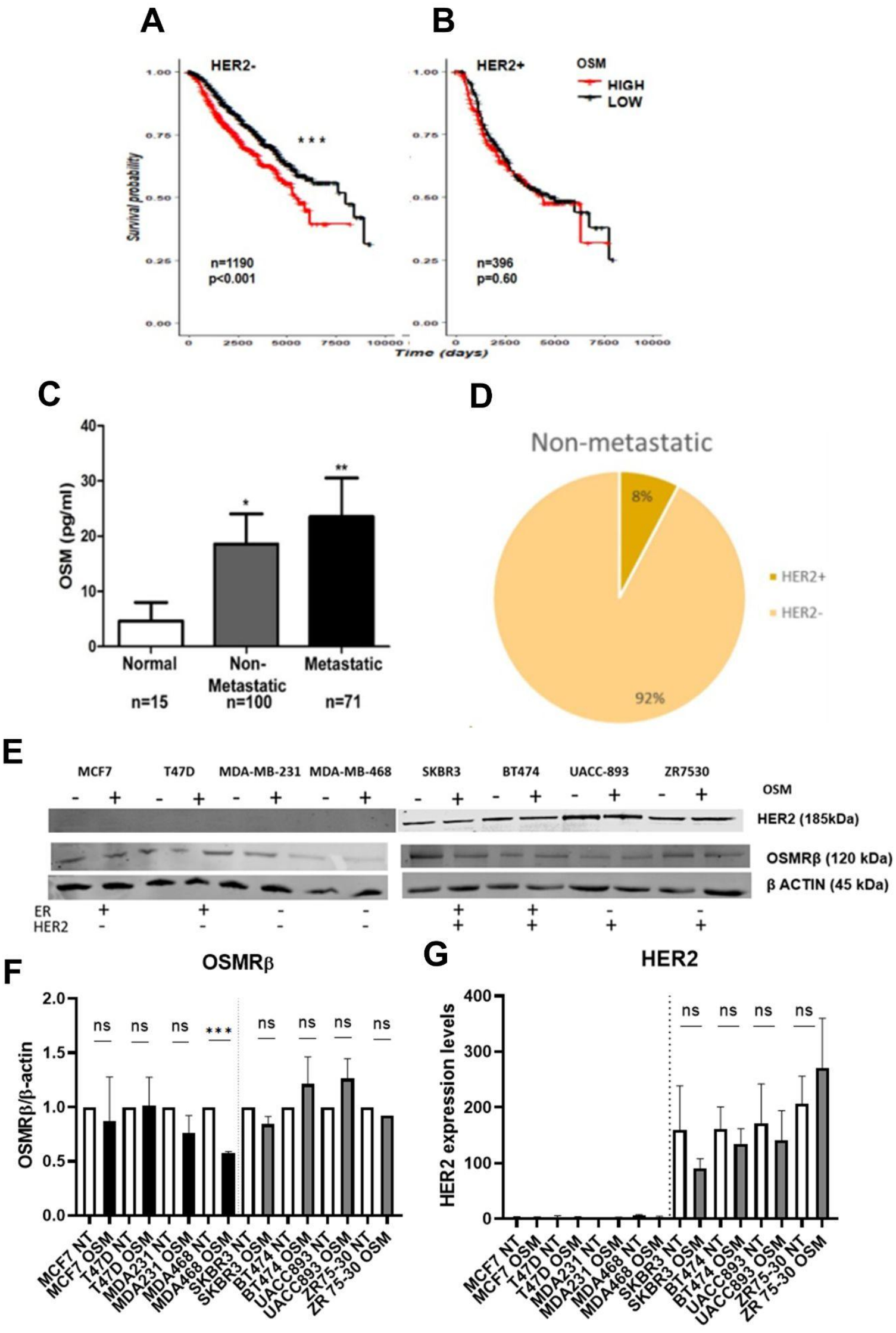
OSM is associated with worse breast cancer survival in a HER2-dependent manner. **A, B.** Kaplan-Meier survival curves show **Patient Metastasis-Free Survival** plotted from Oncomine comparing low OSM and high OSM in HER2- (**A**) and HER2+ (**B**) for 20 years. (n=1190 and n=360, respectively). We observe a relationship between high OSM levels and lower BC patients’ metastasis-free survival in HER2-, but not in HER2+. (Log Rank Test p<0.001). **C**. OSM levels were measured in the serum of healthy individuals and non-metastatic and metastatic breast cancer patients by ELISA. **D**. Pie chart showing non-metastatic breast cancer patients with high serum OSM levels; 92% of these patients’ tumors are HER2-, while only 8% are HER2+. **E**. MCF7, T47D, MDA-MB-231, MDA-MB-468, SKBR3, BT474, UACC, and ZR7530 cells were treated with or without OSM for 48 hours. Expression of HER2 and OSMR***β*** is compared among the cell lines before and after treatment. **F,G.** Densitometry analysis was assessed using Image Studio Lite, and the results were normalized to ***β***-actin levels. Data are represented as the mean +/- SD from three biological replicates. Results were analyzed by unpaired Student’s T-test between control and treatment conditions for each cell line. NS, P<0.001.

### 2. Unbiased transcriptomics analysis identified ribosome biogenesis as the dominant OSM-induced program in HER2- breast cancer cells

To further investigate the relationship between OSM and HER2, the effect of OSM on differentially expressed genes (DEGs) was assessed in HER2+ and HER2- cell lines. RNA-Seq analysis was performed using seven different breast cancer cell lines (4 HER2- and 3 HER2+) treated with or without OSM (25 ng/mL) for 12 hours. The transcriptomics analysis revealed that OSM regulates 7 times more DEGs in the HER2- cell lines (2,167 unique genes), compared to the HER2+ cell lines (314 unique genes) (**Fig. 2A**).

**Figure 2.**
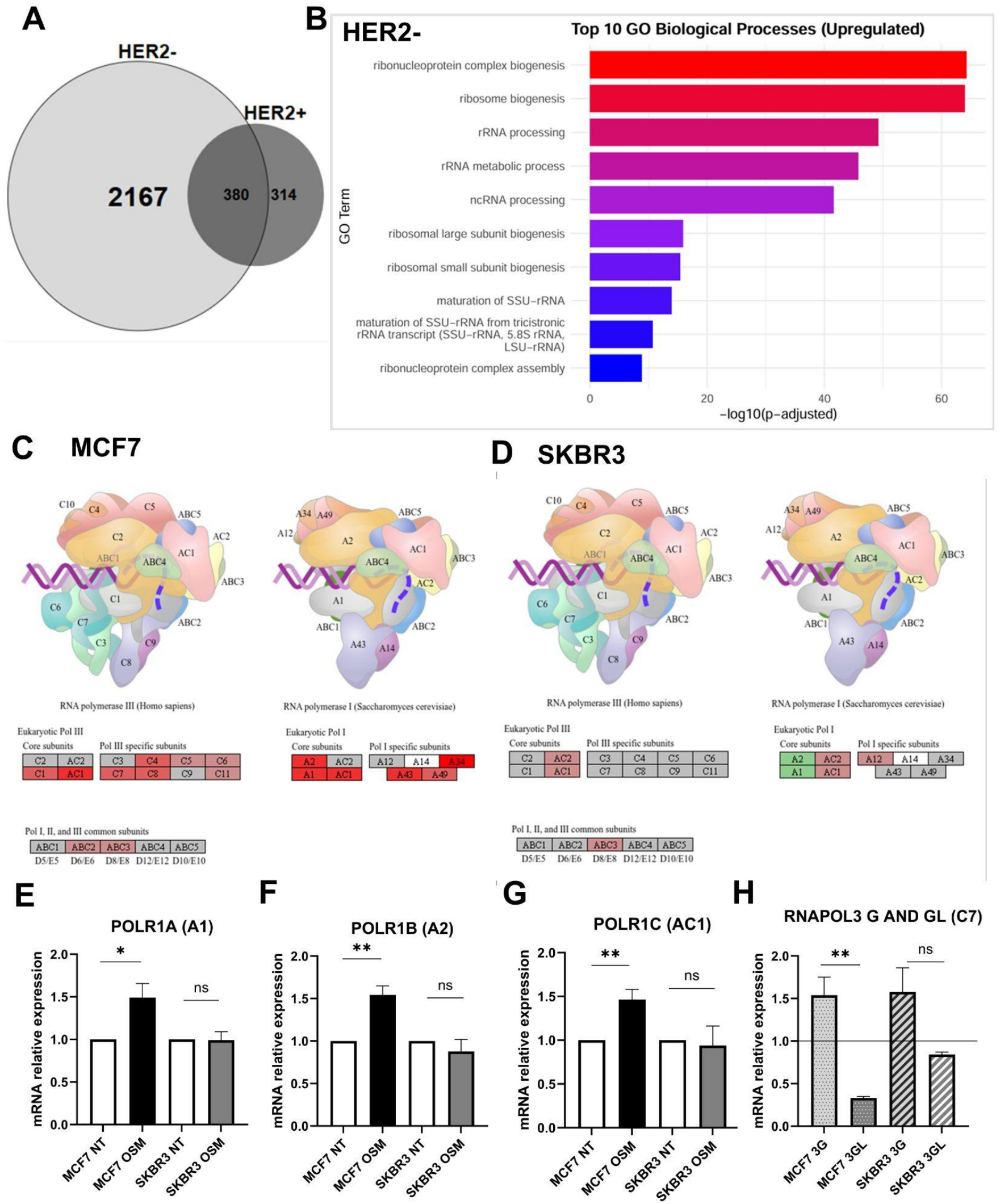
OSM induces Ribosome Biogenesis in HER2- Breast Cancer cell lines. Bulk RNA-Seq analysis was performed on 4 HER2- and 3 HER2+ breast cancer cell lines treated or untreated with 25 ng/mL OSM for 12 hours. **A**. Venn diagram shows the number of DEGs regulated by OSM in each subtype. HER2- is the combined results for MCF7, T47D, MDA-MB-231 and MDA-MB-468 cells, while HER2+ represents the combined results for SKBR3, BT474, and UACC 893 cells. **B.** Gene ontology (biological process) plots show the top 10 (p-adjusted) results for HER2- cell lines combined. GO terms upregulated in HER2- are ribosome biogenesis- or RNA processing-related terms. **C, D.** KEGG plot maps for *RNA polymerase in Eukaryotes* (hsa03020) shows RNA-seq data for MCF7 and SKBR3 cells. **E-G**. RT-qPCR results for RNA pol I core subunits A, B, and C for HER2- and HER2+ BC cell lines show upregulation in HER2- only. **H**. RT-qPCR results for RNApol III for subunit 3GL and 3G, a repressor and a promoter of RNA pol III transcription activity, respectively. Colored maps were made using Pathview from R/bioconductor on R. Red represents increased log2foldchange (>0.5) and green indicates negative log2foldchange(<-0.5). (FDR<0.05).Data are represented as the mean +/- SD from three biological replicates. PCR Results were analyzed by Student’s t-test between control and treatment conditions for each cell line. NS, P>0.05; *, P<0.05; **, P<0.01; ***, P<0.001.

Gene Ontology (GO) analysis and KEGG map results show significant differences between the impact of OSM on HER2- versus HER2+ breast cancer cell lines. The top 10 upregulated GO Biological Processes terms in HER2- breast cancer cell lines were all associated with ribosomal RNA processing or ribosomal synthesis (**Fig. 2B**). Interestingly, none of the top 10 results for the HER2+ cell lines fell in these categories (**Fig. S2A**).This ribosomal signature was striking, because OSM has been studied primarily for its inflammatory, STAT3-driven effects and its role in EMT. These results suggest that OSM-induced ribosome biogenesis (and associated GO terms) could be a mechanism for promoting cancer progression and may be regulated in a HER2-dependent manner.

Using the Pathview tool in R, we created colored maps of the KEGG pathway “Ribosome Polymerase in Eukaryotes-hsa03020” to identify genes that were differentially expressed by OSM in MCF7 and SKBR3 (**Fig. 2C,D**), as they will serve as a model for HER2- and HER2+ BC, respectively. The results show that several RNApol I and III core subunit genes (colored red) were upregulated in MCF7 only, and these RNA-seq results were validated through q-RTPCR, showing an upregulation of subunits A1, A2, and AC1 in MCF7 but not in SKBR3 (**Fig 2E-G**). We also observe an upregulation of 3G (coded by C7) and a downregulation of 3GL (**Fig 2H**), which is a competitive inhibitor of RNApol III activity for 3G, meaning that its activity is promoted by decreasing the transcription of its inhibitor^57^. Similar results were observed for hsa03008-Ribosome Biogenesis in eukaryotes, showing a strong upregulation of the pathway based on RNAseq data (**Fig S2B,C**)

### 3. OSM treatment increases RNA and protein synthesis through enhancing RNA polymerase activity

OSM treatment increased cMYC (a well recognized inducer of RNA pol I, II, and III activity ^35,36^) gene transcription levels significantly in MCF7 (2-fold), T47D (2.4-fold), and MDA-MB-231 (1.8-fold), (all HER2- cell lines), but not in SKBR3 or BT474 (HER2+) cell lines (**Fig. 3A**), proposing a mechanism that explains how OSM promotes RNA pol activity in a HER2-dependent manner. In addition, expression of the rRNA precursors 45S and 5 S by RNA pol I and III was significantly increased in HER2- cell lines only (**Fig 3B and 3C**). Global RNA synthesis was quantified through the incorporation of BrU, a uracil analog, into cells and quantified via immunofluorescence. As expected, RNA synthesis was increased in MCF7 cells (**Fig. 3D**), but most importantly, the nucleolar region, where RNA synthesis takes place, was 1.5 times brighter after OSM treatment for 12 hours (**Fig. 3D,E**). This increase in RNA synthesis or nucleolar activity was not observed in SKBR3 cells (**Fig. 3D-E**), where the difference between groups was less than 10% of the control. Lastly, since ribosomes are crucial for protein synthesis, we wanted to confirm that the newly synthesized rRNAs were used for incorporation into ribosomes and an overall increase in translation. Translation rates in MCF7 and SKBR3 were investigated using the SUnSET assay, described in Piecyk M et al.^58^. A 2.6-fold increase in the levels of puromycin incorporation was found in OSM-treated MCF7 cells (**Fig. 3F,G**), suggesting that OSM increased translation in HER2- breast cancer cells.

**Figure 3:**
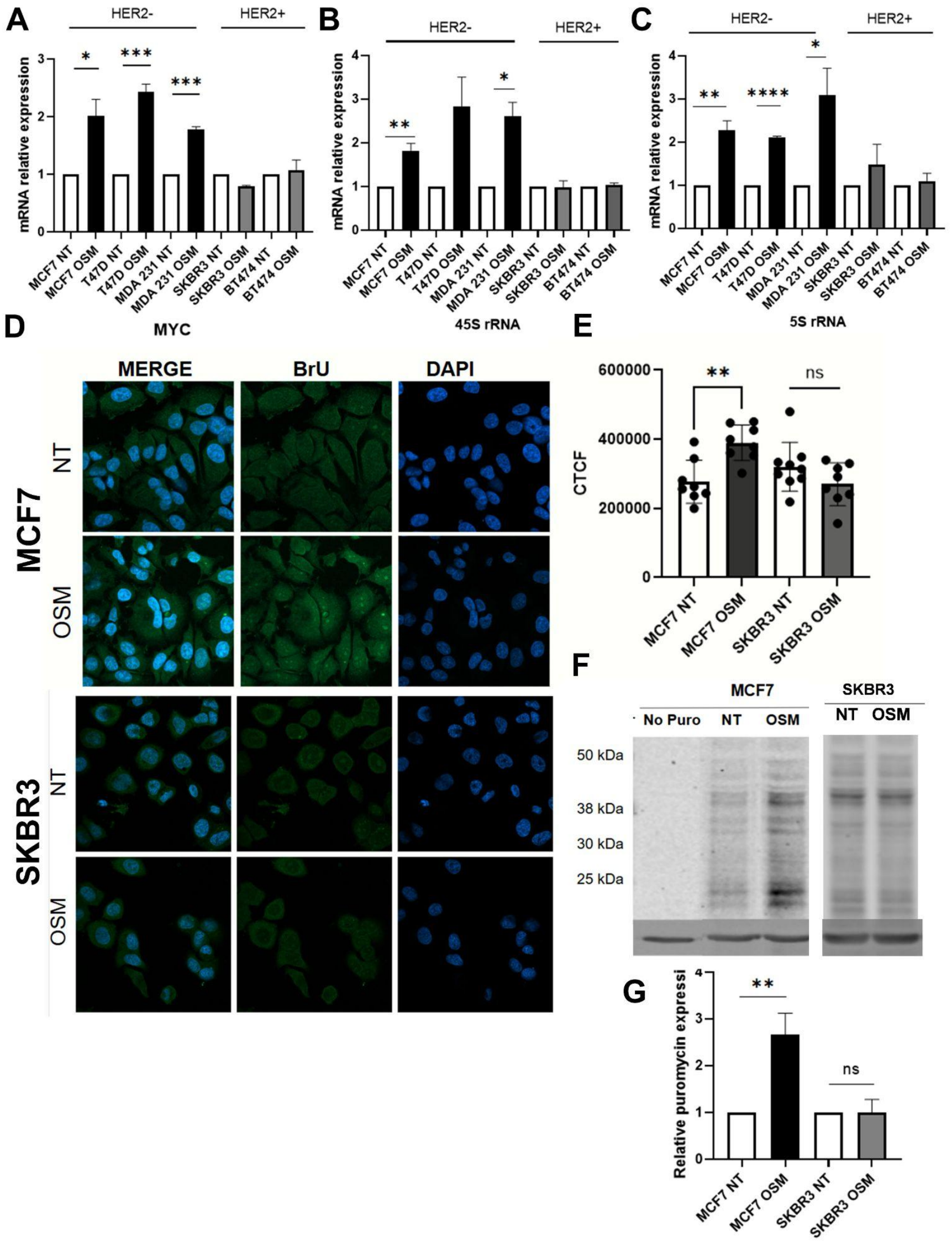
OSM increases RNA and protein synthesis through enhancing RNA polymerase I and III activity. **A-C.** qRT-PCR analysis of HER2- (MCF7, T47D, MDA-MB-231) and HER2+ (SKBR3, BT474) breast cancer cells post 12-hour treatment of OSM shows significant upregulation of MYC, 45S rRNA, 5S rRNA levels in HER2-, but not in HER2+ cells. **D**. Confocal images showing RNA synthesis analysis through 3-hour incorporation of BrU in MCF7 and SKBR3 cells after 12 hours of OSM treatment. **E**. Quantification of fluorescence for anti-BrdU antibody in MCF7 and SKBR3 cells. **F**. Immunoblot showing amounts of puromycylated proteins in MCF7 cells after 12 hours of OSM treatment, and 15 min of puromycin (5ug/mL) treatment. **G**. Densitometry analysis of puromycylated protein expression in MCF7 and SKBR3 cells treated with OSM for 12 hours. Data are represented as the mean +/- SD from three biological replicates. Results were analyzed by Student’s t-test between control and treatment conditions for each cell line. NS, P>0.05; *, P<0.05; **, P<0.01; ***, P<0.001.

### 4. OSM treatment induces common tumorigenic signaling pathways activation

After confirming an association between OSM, HER2, and ribosome biogenesis, we investigated how OSM-driven signaling pathway activation differs between HER2+ and HER2- breast cancer. It was observed that a 15-minute OSM treatment promoted activation by phosphorylation of ERK, AKT, and STAT3 proteins (all of which promote EMT^11,59,60^) in MCF7 and T47D (HER2-) cells to a 2-fold greater extent than in SKBR3 and BT474 (HER2+) cells (**Fig. 4A-D**). Interestingly, the basal levels of some of the phosphorylated proteins, such as pAKT, are higher in the control group of HER2+ cells, which may explain why they do not respond to OSM to the same extent.

**Figure 4.**
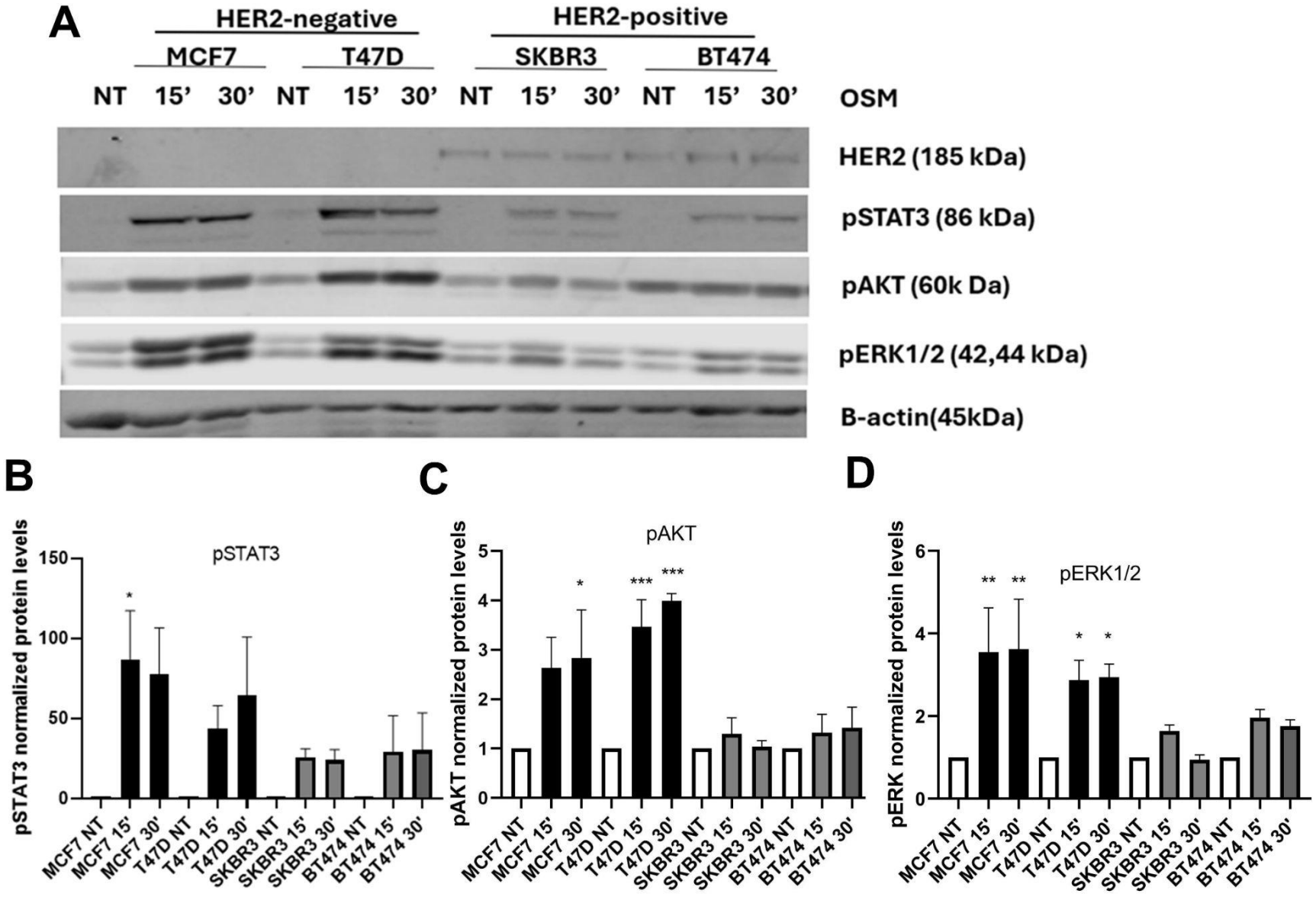
OSM induces pro-tumorigenic signaling in breast cancer cell lines. **A.** Immunoblot of phosphorylated signaling molecules AKT, STAT3, and ERK are shown in MCF7 and T47D (HER2-) cells and compared to those in SKBR3 and BT474 (HER2+) cells after 15 and 30 minute treatments with OSM. **B-D.** Densitometry analysis of relative protein expression levels for pERK, pAKT, and pSTAT3 in MCF7, T47D, SKBR3, and BT474 cells treated with OSM for 15 and 30 minutes and compared to untreated control. Data is represented as the mean +/- SD from at least three biological replicates. Densitometry results were analyzed by one-way ANOVA with Tukey multiple comparisons tests. NS, P>0.05; *, P<0.05; **, P<0.01; ***, P<0.001.

As an increase in RiBi would help cancer cells meet the translational requirements of faster proliferating cells, we investigated the levels of the key cell cycle regulator p53. Our qRT-PCR results showed that p53 gene expression was reduced after a 12-hour OSM treatment in HER2- cells only (**Fig. S3**). Decreased p53 activity will promote cell cycle progression and proliferation, as well as EMT transition^61,62^.

### 5. OSM induces EMT and promotes cell migration

The MAPK, PI3K, and JAK/STAT signaling pathways are closely associated with the induction of an epithelial to mesenchymal transition (EMT) in breast cancer^11,26,59,60^. Furthermore, our lab has previously shown that OSM downregulates E-cadherin levels in T47D cells (HER2-)^63^. Therefore, the difference in OSM-induced EMT in HER2+ versus HER2- breast cancer cells was investigated.

OSM treatment promoted EMT and cell migration in HER2-breast cancer cell lines (**Fig. 5**). OSM induced the expression of SNAIL in MCF7 cells, as seen in our RNA-Seq results, and by qRT-PCR with a 2-fold increase (**Fig. 5A**). At the protein level, OSM also induced SNAIL levels (1.8-fold) (**Fig. 5D, E**).

**Figure 5.**
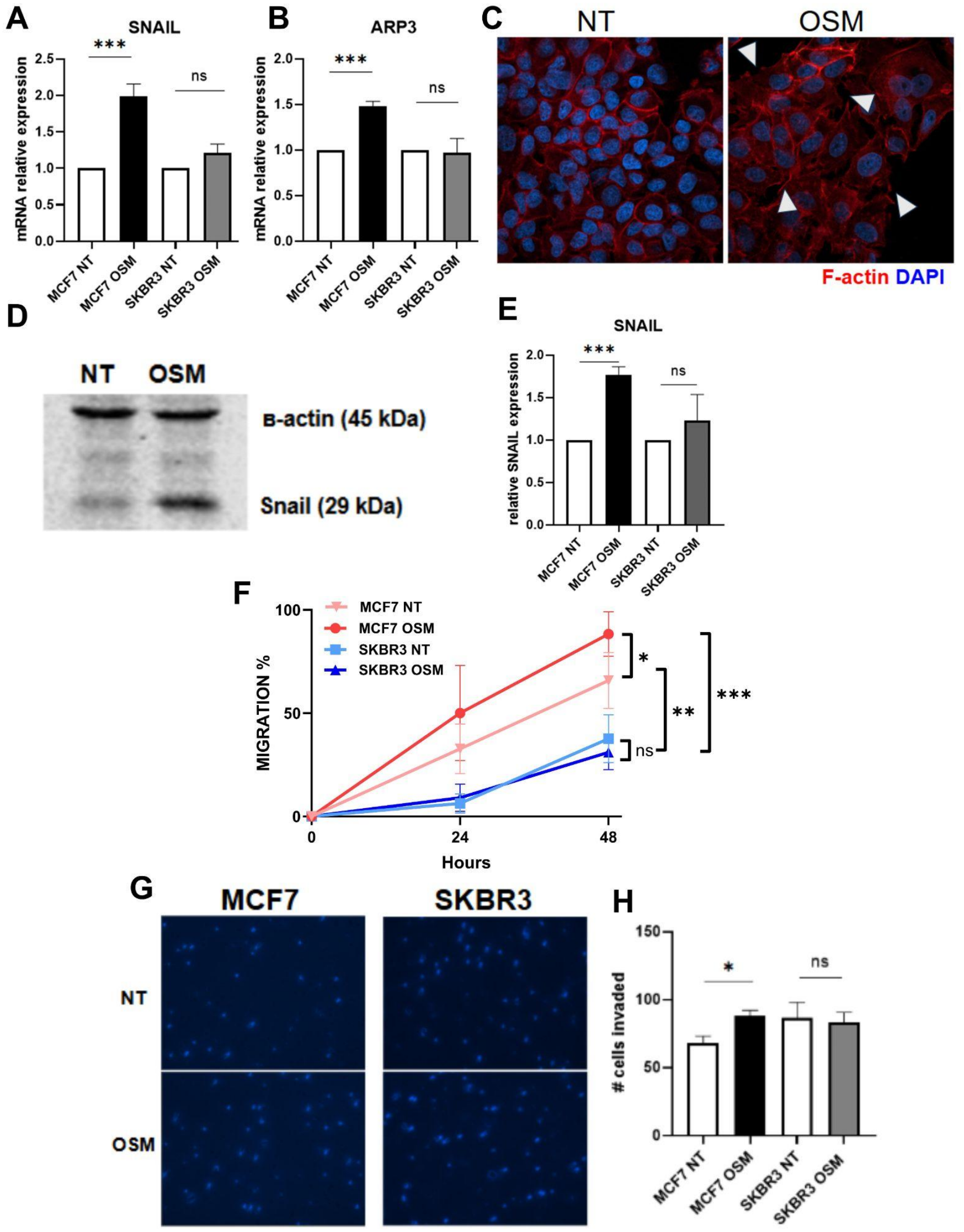
OSM induces phenotypic EMT, morphologic changes, migration, and invasion to a greater extent in HER2- breast cancer cells. **A.** qRT-PCR analysis of MCF7 and SKBR3 breast cancer cells post 12-hour treatment of OSM shows significant upregulation of Snail levels in HER2-, but not in HER2+ cells. **B**. qRT-PCR analysis of MCF7 and SKBR3 breast cancer cells post 12-hour treatment of OSM shows significant upregulation of ARP3 levels in HER2-, but not in HER2+ cells. **C,** Confocal images showing immunofluorescence against F-actin in MCF7 cells treated with or without OSM for 24 hours, showing a change in actin cytoskeleton organization and an increase in lamellipodia structures (arrowheads). **D**.Immunoblot showing Snail levels in MCF7 cells after 24 hours of OSM treatment. **E**.Densitometry analysis of relative protein expression levels for Snail in MCF7 cells treated with OSM for 24 hours and compared to the control. **F**. Data analysis from the wound healing assay, the plot shows the percentage of area covered by cells over time. **G**. Representative images of the invasion assay using MCF7 cells after 16 hours. **H.** Number of MCF7 invaded cells through a matrigel-coated 8.0 μm insert treated with OSM or control RPMI media for 16 hours (n=3). Data are represented as the mean +/- SD from three biological replicates. qRT-PCR results were analyzed by Student’s t-test between control and treatment conditions for each cell line. Cell migration data was analyzed with a two-way ANOVA comparing means. NS, P>0.05; *, P<0.05; **, P<0.01; ***, P<0.001.

Morphological changes in MCF7 cells with OSM treatment (24 hours) were seen by confocal microscopy, including the adoption of a mesenchymal morphology and an increase in lamellipodia structures (**Fig. 5C)**. This was supported by a 1.5-fold increase in ARP3 (responsible for actin nucleation and ramification needed for lamellipodia formation) by qRT-PCR after OSM treatment of MCF7, but not SKBR3 cells (**Fig. 5B**). As lamellipodia are structures that regulate cell migration^64^, a wound healing assay was performed to assess OSM-induced migration in these cells. The results showed that OSM-treated MCF7 cells closed the gap (by “migrating”) 20% faster than untreated cells (**Fig. 5F and Fig S4**). HER2+ SKBR3 cells had a lower migratory capacity that was not significantly changed by OSM treatment at 24 or 48 hours (**Fig. 5F**). Consistent with an EMT and increased migration results, an increase in the invasive potential of MCF7 cells when treated with OSM for 24 hours was also demonstrated (**Fig. 5G,H**). Together, these results suggest that OSM increases migration and invasion in HER2- breast cancer through EMT induction.

### 6. OSM impacts barrier function in MCF7 cells through tight junction downregulation

After analyzing our RNA-Seq, which showed downregulation of the GO term: apical part of the cell (data not shown), OSM’s impact on tight junction expression was assessed. OSM downregulated tight junction expression of the integral protein claudin 3 (2.5-fold), as well as adapter proteins ZO1 (1.6-fold) and ZO3 (3.5-fold decrease) in HER2- MCF7 cells by qRT-PCR (**Fig. 6A,B, and SF6A**). A small decrease in claudin 3 expression and no significant change in ZO1 or ZO3 expression was seen in HER2+ SKBR3 cells. Protein expression of claudin 3 was also decreased (0.6-fold) in MCF7 cells (**SF6B**). Together, these results suggest that OSM stimulation should cause a breakdown of the cell junction in the apical part of HER2- but not HER2+ breast cancer cells. Accordingly, ZO-1 total fluorescence and localization to the tight junction complex was significantly reduced in MCF7 cells after 24 hours of OSM, but not in SKBR3 (**Fig. 6C,D and SF5**). A change in location to the perinuclear area for claudin 3 was also observed, characteristic of more aggressive cancer cells (**Fig. 6D**). Lastly, a loss of polarity and a reorganization of actin fibers into a mesenchymal phenotype was observed in MCF7 cells (similar to what is seen in **Figure 5C**).

**Figure 6.**
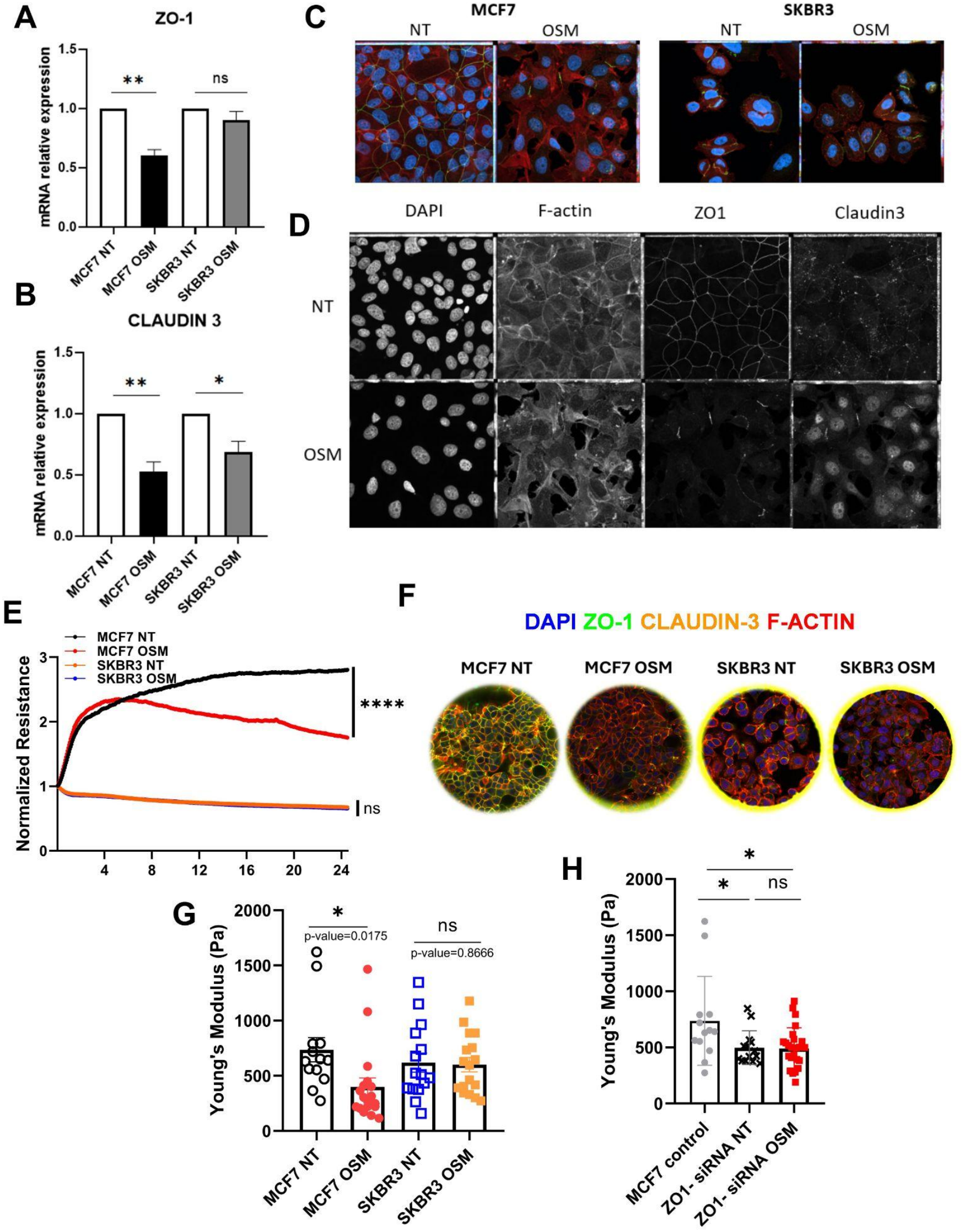
OSM impacts barrier function in MCF7 cells through tight junction downregulation. **A,B**. qRT-PCR analysis of MCF7 and SKBR3 breast cancer cells post 24-hour treatment of OSM shows significant downregulation of tight junction proteins claudin 3, and ZO1 to a greater extent in HER2- than HER2+ cells. **C.** Confocal images (merged) show protein fluorescence levels for DAPI, ZO1, and F-actin in MCF7 and SKBR3 with and without OSM treatment for 24 hours. **D**. Confocal images (grayscale) show protein fluorescence levels for ZO1, claudin 3, and F-actin in MCF7 with and without OSM treatment for 24 hours. **E**. Electrical cell impedance substrate (ECIS) analysis of MCF7 and SKBR3 with and without OSM for 24 hours. **F**. Representative immunofluorescence images of untreated and OSM-treated cells fixed after 48 hours of electrical wounding during ECIS. **G**. AFM nanoindentation experiment results showing the Young’s modulus of MCF7 and SKBR3 cells before and after 24 hours of OSM. **H**. AFM nanoindentation experiment results showing the Young’s modulus of MCF7 control or ZO1 siRNA-treated, after 48 hours of transfection and/or 24 hours of OSM treatment. Data are represented as the mean +/- SD from three biological replicates. Results were analyzed by Student’s t-test between control and treatment conditions for each cell line. NS, P>0.05; *, P<0.05; **, P<0.01; ***, P<0.001. Panels I, J; AFM; For each condition, 5–10 cells were measured per replicate, and **≥3 biological replicates** were performed. Typically, **10–20 F–D curves** were collected per cell and averaged to yield a per-cell modulus

Tight junctions (TJ) are occlusive and will prevent the flow of particles across them, and tight junction breakdown will cause a decrease in resistance. Electrical cell impedance substrate (ECIS) analysis was used to measure membrane resistance. Supporting results (**Fig. 6A,B**) show that OSM prevents newly migrated MCF7 cells from forming mature tight junctions, seen by a lack of recovery of the membrane resistance after 24 hours of OSM treatments compared to the untreated control (p<0.0001) (**Fig. 6E**). Since SKBR3 cells did not form mature tight junctions (**Fig. 6C**), an increase in resistance after wounding the array was not observed (**Fig. 6E**), indicating that they do not have a good membrane barrier function, also characteristic of cells in a later stage in the EMT process. Cells were fixed and stained for ZO1, claudin 3, and F-actin. As expected, results showed a decrease in ZO1 and claudin 3 in OSM-treated MCF7 cells, as well as a disorganization of the cortical actin belt in the cells and epithelial barrier formation (**Fig. 6F**).

Tight junctions and their association with the actin microfilaments affect the distribution of forces in the cells and will directly impact their stiffness^17,65^. To characterize the impact of the downregulation of tight junctions on the mechanical properties of the cells, atomic force microscopy (AFM) nanoindentation assays were performed using MCF7 and SKBR3 cell monolayers treated with or without OSM for 24 hours. Our results showed that OSM treatment decreased the Young’s modulus from 700 to 400 pascals in MCF7 cells, indicating that OSM-treated cells are 45% softer (less stiff) than the untreated cells (**Fig. 6G**). These results were not seen in SKBR3 cells treated with OSM, probably because they do not form good tight junctions *in vitro*^16^. To demonstrate the impact of TJP in cell stiffness, ZO1 was knocked-down via siRNA transfection **(Fig. S6C)**. Transfected MCF7 cells showed a 30% decrease in Young’s modulus compared to the untransfected control cells, and the OSM-induced decrease in Young’s modulus was not found when ZO-1 expression was minimized (**Fig.6H**).

### 7. Inhibition of RNA polymerase attenuates OSM-induced EMT

To investigate the impact of OSM-induced ribosome biogenesis on breast cancer progression, an RNA polymerase III-3G subunit-specific inhibitor, ML60218, was used to prevent both ribosome biogenesis (5S subunit assembly) and translation (tRNA transcription), two of the main roles of RNA Pol III^57,66^. MCF7 cells were treated with OSM and 27 μM of ML60218, and a decrease in RNA Pol3G subunit transcription, but not in RNA pol3GL was observed, demonstrating efficacy and specificity to the G subunit.

To demonstrate the impact of OSM-induced RiBi on the induction of EMT, the levels of EMT-related gene expression were measured after the addition of the RNApol III inhibitor, ML62018. Our results showed that RNApol III inhibition rescued OSM-induced p53 downregulation and attenuated OSM-induced SNAIL expression (**Fig. 7A,B**), indicating that inhibition of RiBi hinders OSM-induced EMT progression.

**Figure 7.**
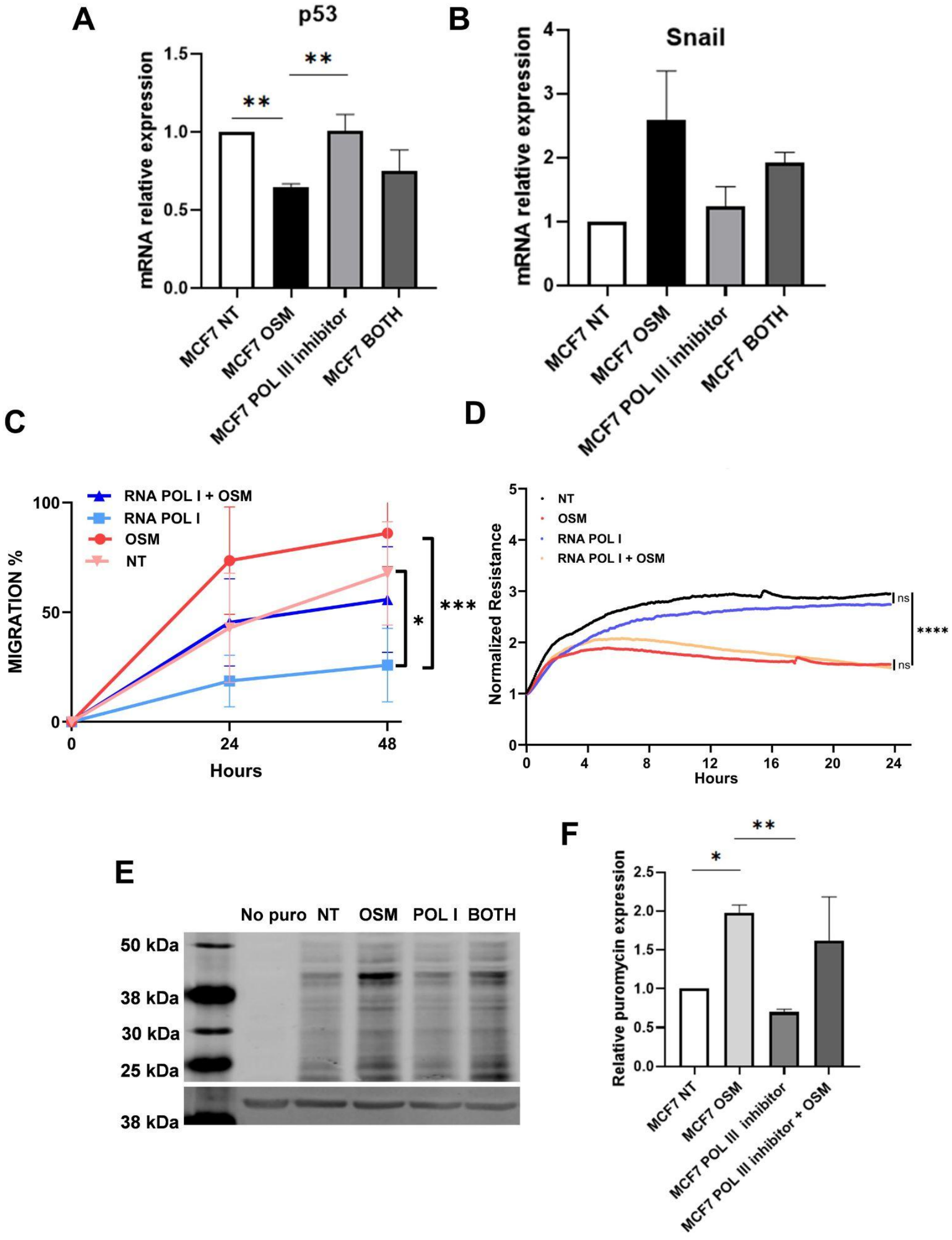
Inhibition of RNA polymerase attenuates OSM-induced EMT. **A, B**. qRT-PCR analysis of MCF7 breast cancer cells treated with 27 uM ML-60218 (RNA pol III inhibitor) and/or 25 ng/mL of OSM for 20 hours, showing mRNA expression levels of EMT-related genes Snail and p53. **C**. Cell migration rate at 0, 24, and 48 hrs in MCF7 cells, untreated, treated with or without ML-60218, and with or without OSM treatment. **D**.Electrical cell impedance substrate (ECIS) analysis of MCF7 cells untreated, treated with or without ML-60218 and/or OSM for 48 hours after plate wounding. **E**. Immunoblot showing levels of puromycylated proteins from MCF7 cells treated with or without ML-60218 and with or without OSM for 20 hours, and treated with puromycin 15 minutes before lysate collection. **F**. Densitometry analysis of puromycin incorporation as shown in panel E). Data are represented as the mean +/- SD from three biological replicates. Results were analyzed using one-way ANOVA with Tukey multiple comparisons tests. NS, P>0.05; *, P<0.05; **, P<0.01; ***, P<0.001.

Regulation of OSM-induced RiBi in EMT was also investigated by adding the RNA pol III inhibitor to the functional wound healing, ECIS, and SUnSET assays. In MCF7 cells, migration capacity was inhibited by RNA pol inhibition, but adding OSM rescued migration to almost the NT levels at 24 and 48 hours (**Fig. 7C and S7A**), indicating that both OSM and RNA polymerase activity impact cell morphology and migratory capacity. To better characterize the tight junction impact on barrier function, the RNA pol III inhibitor with or without OSM was added to MCF7 cells to measure impedance over 48 hours. It was found that OSM decreased impedance over time (as shown in **Figure 7D**), but also that the RNA pol inhibitor has a mild effect on maintaining resistance over time for 24 hours (**Fig. 7D**). When looking at the ZO-1, claudin, and occludin levels of those cells, it was found that inhibiting RNA polymerase did not impact ZO-1 levels, and when OSM was added, some ZO-1 levels were seen, although the cells were also disorganized (**S7B**). Lastly, as hypothesized, we found that inhibiting RNA pol III had a negative effect on translation rates, since a decrease in puromycylated proteins in the SUnSET assay was seen (**Fig. 7E,F**). A complete inhibition of translation was not seen, as tRNAs were reused from a pool, but after 12 hours, some impact can be appreciated. Together, these results show that inhibition of RiBi attenuates OSM-induced EMT, demonstrating the importance of increased translational capacity and the adoption of a mesenchymal phenotype.

### 8. OSM promotes breast cancer progression and ribosome biogenesis *in vivo*

To confirm the novel association between OSM and RiBi demonstrated *in vitro*, we performed an *in vivo* study to demonstrate changes in RiBi genes in OSM-promoted breast cancer progression. We injected two million MCF7-Luc cells, which were further modified to express rhOSM or an empty vector (EV), into the fourth mammary fat pad of balb/c nude female mice and monitored tumor growth for 32 days using calipers and bioluminescence (**Fig. 8A,B and SF8**). At experimental endpoint, final tumor volume measurements were taken using a ruler and not calipers **(Fig. 8C**), and the volumes between groups were compared. As shown in **Fig. 8C**, tumors from the OSM overexpressing MCF7 cells were larger and more vascularized than the EV control group. Total RNA was isolated from tumor tissue, and the expression of several genes associated with RiBi were assessed via qRT-PCR. As shown, expression of RNApol I subunits A, B, and C (**Fig. 8D-F**) were 45 to 90 times higher for the OSM overexpressing tumor cells compared to the control, suggesting that OSM promoted RiBi *in vivo*. Similarly, results were found for MYC expression (18 times higher) (**Fig. 8I**), which is a major transcription factor and regulator of cell metabolism, as well as directly promoting RNA polymerase activity.

**Figure 8.**
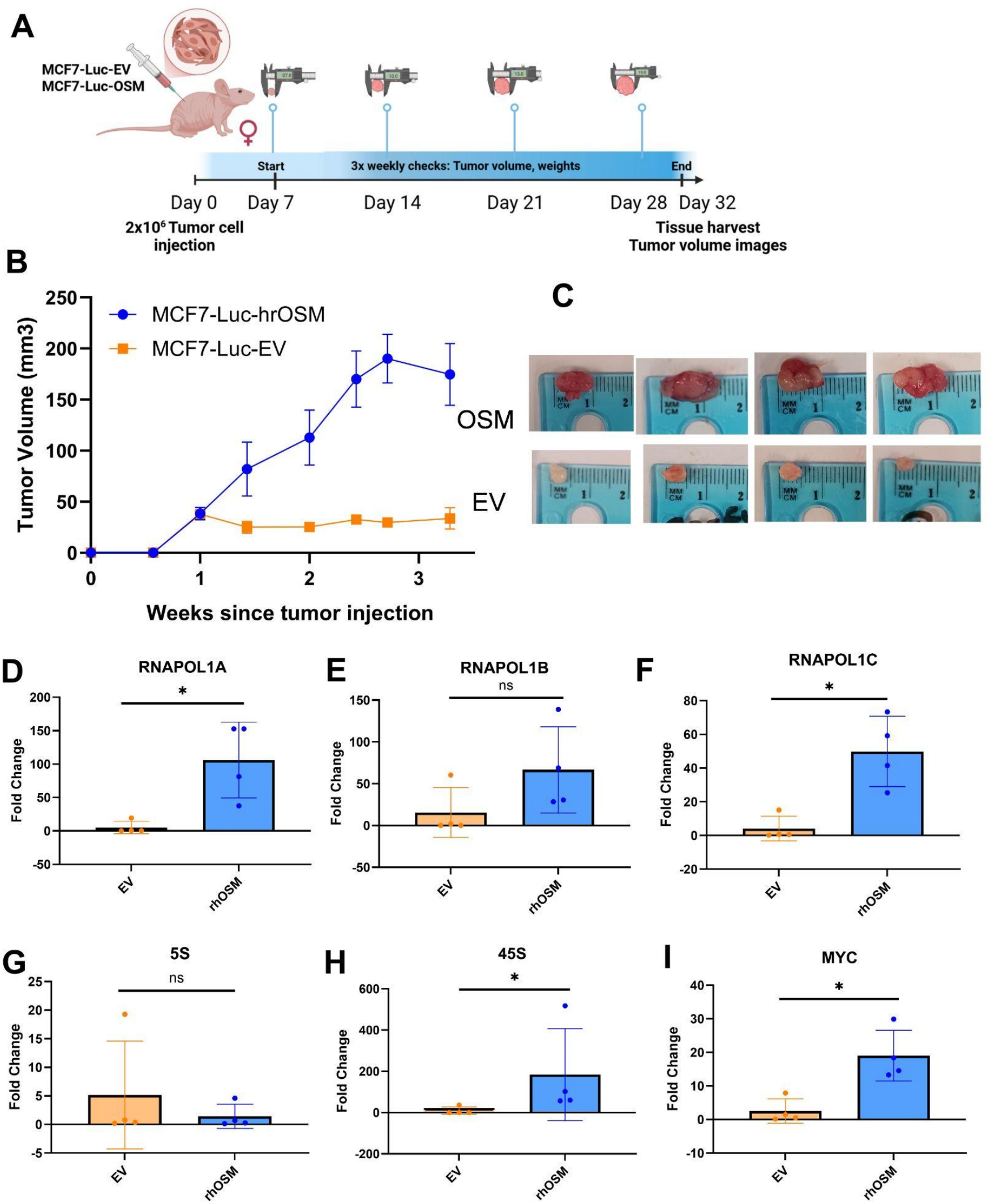
OSM promotes breast cancer progression and RiBi in vivo. **A.** Schematic figure of the experiment, **B**. Tumor volumes measured using calipers 3x weekly. **C**. Images of tumor volumes at endpoint. **D-H**. qRT-PCR analysis of RNA polymerase subunits and rRNA precursor from RNA isolated from tumor tissue. **I**. qRT-PCR analysis of MYC. Data are represented as the mean +/- SD from four biological replicates. PCR Results were analyzed by Student’s t-test with Welch’s correction between control both groups. NS, P>0.05; *, P<0.05; **, P<0.01; ***, P<0.001.

## Discussion

This study identified ribosome biogenesis (RiBi) as a previously unrecognized target of the inflammatory cytokine oncostatin M (OSM) and shows that it is engaged in a HER2 status-dependent manner. **Three findings are new. First,** to our knowledge this is the first report that OSM activates RNA polymerase I and III transcription (45S and 5S rRNA, POLR3G/POLR3GL, c-MYC) and increases global translation, in breast cancer cells and in tumors. **Second,** OSM disrupts tight junction integrity and decreases tumor-cell stiffness in association with loss of ZO-1, identifying a previously unrecognized effect of OSM on cancer cell mechanics. **Third,** these effects are largely restricted to HER2- cells, which provides a candidate mechanism for the HER2-dependent association between OSM and patient survival and suggests that HER2- patients are the group most likely to benefit from anti-OSM/OSMR therapy. Overall, these results link inflammatory signaling, translational capacity, and mechanobiology in a single OSM-RiBi-EMT axis.

Patient-derived data from the Curtis dataset (Oncomine) revealed that high tumor OSM expression was consistently associated with poor survival (p<0.001). However, when stratified by subtype, our results showed that high OSM expression was strongly associated with poor survival in HER2- (p<0.001) breast cancer patients, but not in HER2+ patients (p<0.6). These findings are supported by IHC samples published by Bottai et al, showing higher OSM levels in TNBC (HER2-) patients’ tissue compared to luminal B (HER2+) breast cancer patients^67^ (p<0.01). This divergence suggests that the biological consequences of OSM are context-dependent and likely shaped by HER2 signaling status.

Previously published data from our lab demonstrated higher OSM levels in breast cancer patient serum in both metastatic and non-metastatic stages compared to healthy non-cancer volunteers^68^. Further characterization of the sera data, showed that of those non-metastatic patients with high OSM levels, a large majority were HER2-, and less than 10% were HER2+, suggesting that it is uncommon for HER2+ patients to show high OSM levels. Other studies from our lab have demonstrated that OSM potentiates preintravasation events, increases CTC counts, and promotes breast cancer metastasis to bone and lung in TNBC *in vivo* models ^6,69^. However, this relationship has not been studied in HER2+ cell lines.

OSM has a well-established effect on promoting cancer progression^6,8,42,70^. After OSM binds to the OSMR complex, several signaling pathways are activated, including JAK/STAT3, MAPK/ERK, and(PI3K/AKT) pathways. Its effects have been seen in many cell types, *including chondrocytes*^71^*, lung fibroblasts*^72^*, hepatocytes*^73^*, mesenchymal stem cells*^74^*, cardiac myocytes*^75^*, trophoblasts*^76^*, and several tumoral cell types like ovarian*^77^*, endometrial*^78^*, breast*^42,79^*, osteosarcoma*^70^*, and glioma cells*^80^. In breast cancer specifically, these effects have been shown by our lab and others in MCF7, T47D, and TNBC MDA-MB-231 and mouse 4T1.2 cells^79,81,82^, however OSM does not seem to have the same effects on HER2+ BC cells. Our study shows that, as expected, OSM increased the levels of phosphorylated signaling pathway effectors, including those from the JAK/STAT, PI3K/AKT, and MAPK cascades, in HER2- cells to a greater extent than in HER2+ breast cancer cells. HER2+ cells also showed higher basal expression of these phosphorylated proteins, indicating pre-existing activation of these pathways, which could explain OSM’s limited impact promoting disease progression in these cells. These results may explain why OSM correlates with a worse patient survival specifically in HER2- breast cancer, underscoring its relevance as both a biomarker and a potential therapeutic target in this subset of disease.

Our bulk RNA-Seq study confirmed the close relationship between OSM stimulation and HER2 status, showing a 6-fold increase in the number of differentially expressed genes (DEGs) in HER2- breast cancer cell lines compared to HER2+ and indicating that HER2- breast cancer cell lines are more responsive to OSM treatment than HER2+ lines.

An unexpected and novel finding from our RNA-Seq analysis is the discovery that OSM upregulates the expression of genes associated with ribosome biogenesis (RiBi), particularly in HER2- breast cancer. There is plenty of evidence supporting this link between increased ribosomal assembly and cancer progression, as nucleolar hypertrophy and increased protein synthesis are considered close indicators of cancer cells^31,83,84^. Overall, about 30% of all ribosomal proteins have been associated with cancer^32,85^, and emerging evidence indicates that inflammation plays a key role in the regulation of ribosome biogenesis^35,38,39^. Nonetheless, to our knowledge, no previous study has linked OSM to increased RiBi. STAT3, the main effector of OSM receptor signaling, was recently shown to promote RNA polymerase III-directed transcription through the miR-106a-5p/TP73 axis^44^, and OSM is known to induce c-MYC and suppress p53, both of which regulate RNA polymerase I and III. These known OSM/STAT3 targets provide a plausible route to the RiBi program we observe, which we now show to be HER2-gated. Although enhanced RiBi has historically been linked to a faster proliferative rate^57,66,86–88^, a common attribute in cancer cells, recent studies have shown that RiBi is actually required for EMT transition and cellular dedifferentiation^28,29,38,62,89,90^. We hypothesize that OSM worsens cancer outcomes in HER2- through hyperactivating RiBi because it allows the cells to meet the higher translational demand of cells undergoing EMT. Here, we demonstrated that OSM promotes transcriptional activation of RNA polymerase I and III and drives global increases in RNA synthesis and protein translation in HER2- cells only.

Mechanistically, one potential explanation for the HER2 subtype-specific effect of OSM on RiBi is its ability to upregulate c-Myc, a master regulator of RNA polymerase I/III activity and ribosomal gene transcription^35,36,66^. Our data shows that c-Myc activation as a result of OSM stimulation was only observed in HER2- cell lines, whereas c-Myc levels in HER2+ cells remained unchanged. Moreover, this study shows that OSM promotes the downregulation of the constitutively expressed POLR3GL, a repressor of RNA POLIII, and increases expression of the promoter, POLR3G, in HER2- cells but not in HER2+, suggesting that OSM promotes the transcription of RNA polymerase III in HER2- cells. Some studies have shown that RNA polymerase III transcription is needed for c-Myc-induced cellular transformation^37^. These findings imply that HER2+ cells, which already show increased protein synthesis and constitutive proliferative signaling through HER2 amplification^48,60,91^, may not require OSM-mediated enhancement of RiBi to promote cancer progression. These results were also confirmed *in vivo*, where tumors from OSM-overexpressing MCF7 cells grew larger, and expressed higher levels of RNApol genes, RNA subunits, and MYC activity compared to EV control cells.

As previously mentioned, a major consequence of OSM stimulation is the induction of EMT^9,11,74^, and this has been extensively shown in HER2-, but not in HER2+. OSM signaling promotes breast cancer metastasis by initiating EMT, VEGF expression and angiogenesis, and enzymatic protein secretion leading to the degradation of the basement membrane surrounding the invasive ductal carcinoma tumor^68,74,92–95^. We found that the human-derived HER2- breast cancer cell lines treated with OSM showed a downregulation of tumor suppressor p53 expression as well as a reduction of E-cadherin expression (data not shown), accompanied by an upregulation of transcription factor Snail, which, together, represent a major phenotypic change indicating the activation of the EMT program^38,96,97^. Importantly, these phenotypic changes were observed in HER2- epithelial-like cancer cells but not in HER2+ cells, where OSM treatment did not significantly alter EMT markers, likely because HER2+ cells such as SKBR3 already exist in a partial or hybrid EMT/mesenchymal state^15,16^.

OSM, as an inflammatory cytokine, has a well-documented effect on reducing epithelial barrier function^13,14,98^. Specifically, it has been shown that high OSM levels induce epithelial barrier dysfunction in human nasal epithelium^14^ and blood-brain-barriers (BBB)^13^. In our study, OSM downregulated claudin3, ZO1, and E-cadherin, which are essential proteins for maintaining the tight junction and adherent junction complexes, respectively. Cell-cell junction breakdown, as happens in HER2+ breast cancer cell lines^15,16^, will lead to decreased cell adhesion and increased EMT.

The morphological changes associated with EMT impact a cell’s biomechanical properties. OSM-treated HER2- cells exhibited decreased membrane resistance and increased membrane elasticity. Mechanistically, we hypothesize that the loss of ZO-1 and cytoskeletal remodeling redistributed cellular forces, altering mechanotransduction and enabling enhanced motility. Increased elasticity is a feature of aggressive cancer cells, such as those undergoing EMT^17,18,99–103^ Our results provide a link between OSM-induced impairment of membrane function, cell-cell junction breakdown, and cell biomechanics. By contrast, HER2+ cells, which already have impaired cell–cell junctions and high baseline elasticity^15,16^, did not exhibit further changes upon OSM stimulation.

Cells undergoing EMT have increased translational requirements^30,32^, since they need to adopt a new structural and transcriptional phenotype, and synthesize *de novo* cytoskeletal proteins^26–29^. Moreover, the tumor suppressor and key player in EMT progression, p53, is downregulated by hyperactive ribosome biogenesis^31,35,38,39,104^. Therefore, we hypothesized that OSM-induced EMT could be mediated by an increase in RiBi. Our findings suggest that OSM-induced EMT is closely linked to ribosome biogenesis. Inhibition of RNA polymerase III by ML60218 reduced OSM-induced EMT features such as increased cell migration and Snail upregulation, and restored decreased p53 and ZO-1 expression. These results suggest that OSM acts as a dual driver in HER2- cells: promoting both the phenotypical changes of EMT and the metabolic capacity through RiBi to support this transition.

In conclusion, we have shown for the first time that the association of high-tumor OSM expression and poor prognosis occurs in HER2-, but not HER2+, breast cancer patients. Furthermore, we have established a relationship between OSM and ribosome biogenesis primarily in HER2- breast cancer, expanding the role of this inflammatory cytokine in the promotion of cancer progression *in vitro* and *in vivo*. Our *in vitro* studies suggest that OSM induces cancer cell EMT, increased elasticity, migration, and invasion in HER2-breast cancer cell lines through stimulating ribosome biogenesis. Importantly, taken together, these results suggest that HER2- breast cancer patients would benefit to a much greater extent than HER2+ patients from anti-OSM/OSMR therapeutics currently in development.

Future studies should aim to elucidate the interaction between HER2 signaling and OSM-mediated breast tumor progression *in vivo*. Animal studies are recommended to validate the contribution of OSM-induced RiBi and EMT to metastasis and identify if inhibition of RNA polymerase activity, c-Myc signaling, or proliferative signaling inhibition would impact OSM’s effects in HER2- and HER2+ tumors. Finally, research efforts should explore whether OSM expression or OSM–RiBi gene signatures could serve as prognostic biomarkers in HER2- breast cancer and whether therapeutic targeting of the OSM–RiBi–EMT axis may improve outcomes in this patient population.

## Notes

### Competing Interest Statement

The authors have declared no competing interest.

