## Supplementary data for "Novel OSM-induced Ribosome Biogenesis promotes HER2-negative breast cancer progression through EMT and cytoskeletal reorganization"

### SUPPLEMENTARY METHODS AND RESULTS

#### Bioinformatics analysis

Analyses were performed on 1,097 breast tumor samples and 114 normal breast tissue samples obtained from The Cancer Genome Atlas (TCGA) using the GEPIA2 shared database (http://gepia2.cancer-pku.cn/#index)[1] to assess discrepancies in OSM and POLR1A expression in BC. Additionally, UALCAN datasets (https://ualcan.path.uab.edu/cgi-bin/ualcan-res.pl)[2] were used to examine OSM and POLR1A expression in different BC subtypes and disease stages.

The KEGG pathway plots were generated in R using the pathview package[3] and log2 fold change values and ENTREZID values from RNA sequencing data of the HER2+ and HER2- cell lines. The data was cleaned to remove duplicate values and missing/NA entries, then sorted in decreasing order of log2 fold change and analyzed using the pathview function, specifying human pathways. These plots were generated to assess the broad trends in ribosome biogenesis, where green boxes represent a downregulation of each particular gene in the OSM-treated cells relative to untreated cells, and red represents an upregulation. White boxes indicate that the particular gene was not mapped, and grey indicates that the gene was mapped but differential expression was not observed.

Samples for bulk RNA sequencing were sent to Novogene for library prep, sequencing, and initial bioinformatics. Libraries were sequenced using paired-end 150 bp. Raw reads containing the adapter sequence, poly-N, or low-quality bases were removed using fastp (Chen et al., 2018)[4]. The cleaned reads had a Q30 of 87.9-93.7%. They were aligned with HISAT2 v2.0.5 (Kim et al., 2015)[5] to the GRCh38.p12 (GCA_000001405.27) assembly with Ensembl gene annotation updated July 2018. Gene-level read counts were quantified by featureCounts v1.5.0-p3[6] (Liao et al., 2014). FPKM were computed by Novogene using these counts and gene length.

The quantified genes were filtered by biotype, leaving protein-coding genes and small/structural noncoding RNAs (protein coding, miRNA, Mt_rRNA, Mt_tRNA, rRNA, snoRNA, and snRNA) and genes with consistently low read counts (<10) were removed (Sha et al., 2015)[7], resulting in retention of a quarter of the original genes identified (15,772 of 58,735 retained).

We followed the DESeq2 workflow (v1.42; Love et al., 2014)[8] to compare OSM vs no OSM within cell line, with both Cook’s distance outlier filtering and independent filtering turned off. To study differential expression by HER2 status, we fit separate models to each status using lmerSeq (v0.1.7; Vestal et al., 2022)[9] using the variance-stabilizing transformation from DESeq2 (blind = FALSE) computed within each subset. In these models OSM treatment was the fixed effect and cell lines were fit as a random effect. The model was fit by gene with REML and Satterthwaite degrees of freedom. All comparisons were adjusted for multiplicity and considered significant with FDR-adjusted p-value <= 0.05 (Benjamini and Hochberg, 1995)[10].

Analyses were conducted in R version 4.3.3 (R Core Team, 2024)[11] using the RStudio IDE (Posit team, 2024)[12] and tidyverse (v2.0.0, Wickham et al., 2019)[13] in addition to other identified software.

**Table S1: Breast Cancer Cell Line Subtypes and Receptor Status**

| Cell Line | ER | PR | HER2 | Subtype |
|---|---|---|---|---|
| **MCF7** | + | + | – | Luminal A |
| **T47D** | + | + | – | Luminal A |
| **ZR75-30** | + | + | + | Luminal B |
| **BT474** | + | + | + | Luminal B |
| **SKBR3** | – | – | + | HER2-enriched |
| **UACC-893** | – | – | + | HER2-enriched |
| **MDA-MB-231** | – | – | – | Triple-negative |
| **MDA-MB-468** | – | – | – | Triple-negative |

**Table S2: Oligonucleotide Pairs for Genes Used in qRT-PCR mRNA Analysis**

| Oligonucleotide | Base Pairs (5’-3’) | Oligonucleotide | Base Pairs (5’-3’) |
|---|---|---|---|
| *GAPDH* | FW- GTTAGCTAGGAATAGCGATAGA<br>RV- AGCATTAGTACAGTTAGCATGC | RNAPOL1A | FW- GGTGAAGCCAAAGGCAGATGTC<br>RV- TATGATGCGGCTTCTGGCAGGT |
| CINGULIN | FW-CAAGGAGGATCTTAGAGCCACC<br>RV-TGGCGAGTATCTCCAGCACTAG | RNAPOL1B | FW- CACAACCAGAGTCCACGGAACA<br>RV- TCACCAAGGGACTCTGAGGAGT |
| CLAUDIN 3 | FW- GCCTTCATCGGCAGCAACATCA<br>RV- AGCGAGTCGTACACCTTGCACT | RNAPOL1C | FW- GTTTCGTCTCCAGGTCAGATGC<br>RV- CCTCTGGAAAGAGATCAGCCTG |
| ZO1 | FW-GTCCAGAATCTCGGAAAAGTGCC<br>RV-CTTTCAGCGCACCATACCAACC | RNAPOL3G | FW- CCTGATGTAGTGTTGAAACCACC<br>RV- CAACTCCTGTTTCAAAGCCAGCA |
| ZO3 | FW-GCTTCCTCAAGGGCAAGAGCAT<br>RV-CGTGTCAGGTTCTCGAATGGCA | RNAPOL3GL | FW- CTGGCACTGAAGCAAGAGCTAC<br>RV- GATGGCATTGTCAATCGGCAATG |
| OCCLUDIN | FW-ATGGCAAAGTGAATGACAAGCGG<br>RV-CTGTAACGAGGCTGCCTGAAGT | SOCS3 | FW- CATCTCTGTCGGAAGACGTCA<br>RV- GCATCGTACTGCTCCAGGAACT |
| SNAIL | FW-TGCCCTCAAGATGCACATCGGA<br>RV-GGGACAGGAGAAGGGCTTCTC | 45S | FW- GAACGCTGGTGTGTCGTT<br>RV- GCGTCTCGTCTCGTCTCACT |
| P53 | FW-CCTCAGCATCTTATCCGAGTGG<br>RV-TGGATGGTGGTACAGTCAGAGC | 5S | FW- TCGTCTGATCTCGGAAGCTAA<br>RV- AAGCCTACAGCACCCGGTAT |
| ARP3 | FW-TGCCTTAGCTGCATCTTGGACC<br>RV-CTGCCAATCACATACCCTTCAGC | CMYC | FW- CAAGAGGCGAACACACAACG<br>RV- GTCGTTTCCGCAACAAGTCC |

**Table S3**: **Antibodies and dilution used for immunofluorescence**

| Target | Antibody/Species | Dilution | Condition | Secondary Antibody |
| --- | --- | --- | --- | --- |
| ZO-1 | ZO-1 -Alexa Fluor 488 | 1:1600 | 4 ºC overnight | conjugated |
| Claudin 3 | Claudin 3- Rabbit | 1:100 | 4 ºC overnight | Goat anti Rabbit - Alexa Fluor 566 |
| F-actin | Phal.loidin- Alexa Fluor 647 | 1:400 | 30 min RT | conjugated |
| BrU | BrdU-Alexa Fluor 488 | 1:100 | 4 ºC overnight | conjugated |
| DNA | Mounting media with NucBlue | n/a | 30 seconds, leave-in | n/a |

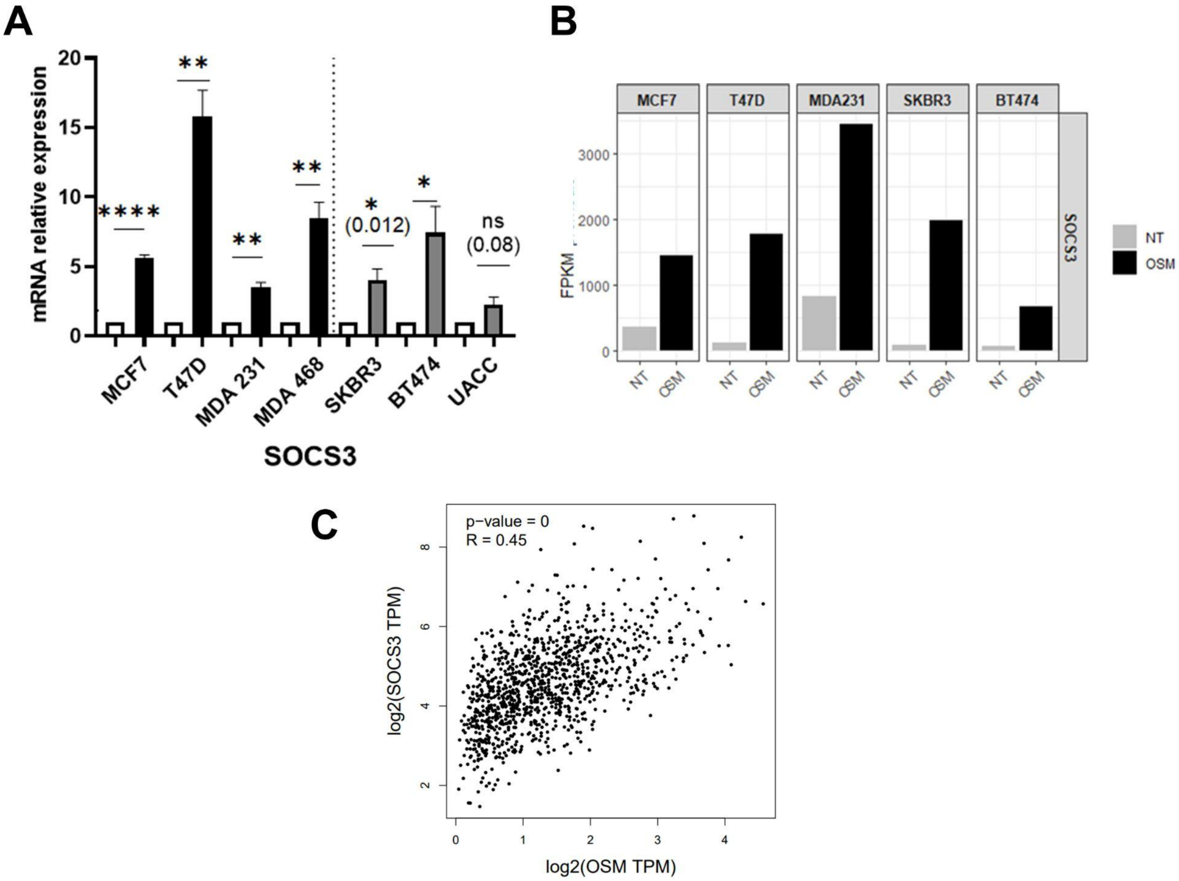

**Figure S1. OSM promotes SOCS3 expression in human breast cancer cells, and their expression is positively correlated in human breast cancer samples.**

**S1a,** RT-qPCR results for SOCS3 gene after 12 hours of OSM treatment, to show that OSM does promote the transcription of suppressor of cytokine signaling 3, a normal response after cytokine treatment to inhibit STAT3 phosphorylation and counteract the effect of increased cytokine levels. These results show that all cell lines actually respond to OSM (have a functional receptor). **S1b**, SOCS3 gene expression plots showing mean FPKM per condition, before and after 12 hours of OSM treatment. **S1c**, correlation studies between SOCS3 and OSM from TCGA gene expression in BRCA.

Data are represented as the mean +/- SD from three biological replicates. PCR Results were analyzed by Student's t-test between control and treatment conditions for each cell line. NS, $P>0.05$; *, $P<0.05$; **, $P<0.01$; ***, $P<0.001$.

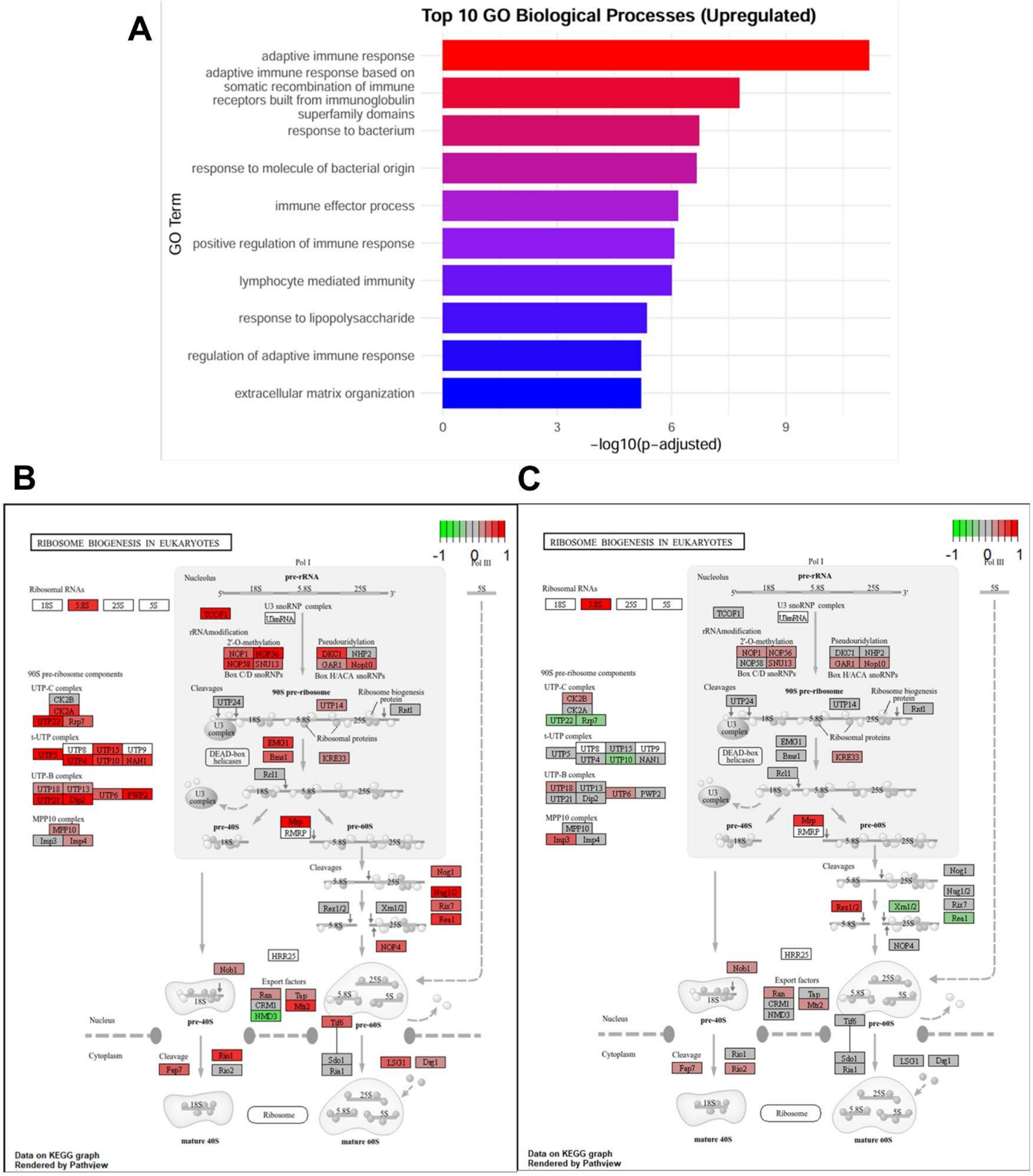


**Figure S2. OSM-induced Ribosome Biogenesis happens predominantly in HER2- cell lines.**

**S2A.** Gene ontology (biological process) plots show the top 10 (p-adjusted) results for HER2+ cell lines combined. **S2B, C**. KEGG view of a metabolic pathway (*hsa03008,* Ribosome Biogenesis in eukaryotes) with gene expression data of MCF7 and SKBR3 cells. Coloured maps were made using Pathview from R/bioconductor on R. Red represents increased log2foldchange (>0.5) and green indicates negative log2foldchange(<-0.5). (FDR<0.05).

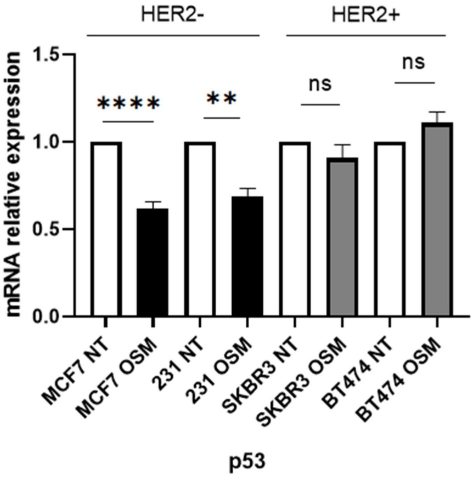


**Figure S3. OSM reduces P53 levels in HER2- only.**

qRT-PCR analysis of HER2- (MCF7, T47D, 231) and HER2+ (SKBR3, BT474) breast cancer cells post 12-hour treatment of OSM shows significant downregulation of p53 levels in HER2-, but not in HER2+ cells. Data are represented as the mean +/- SD from at least three biological replicates. PCR Results were analyzed by Student's t-test between control and treatment conditions for each cell line. NS, P>0.05; *, P<0.05; **, P<0.01; ***, P<0.001.

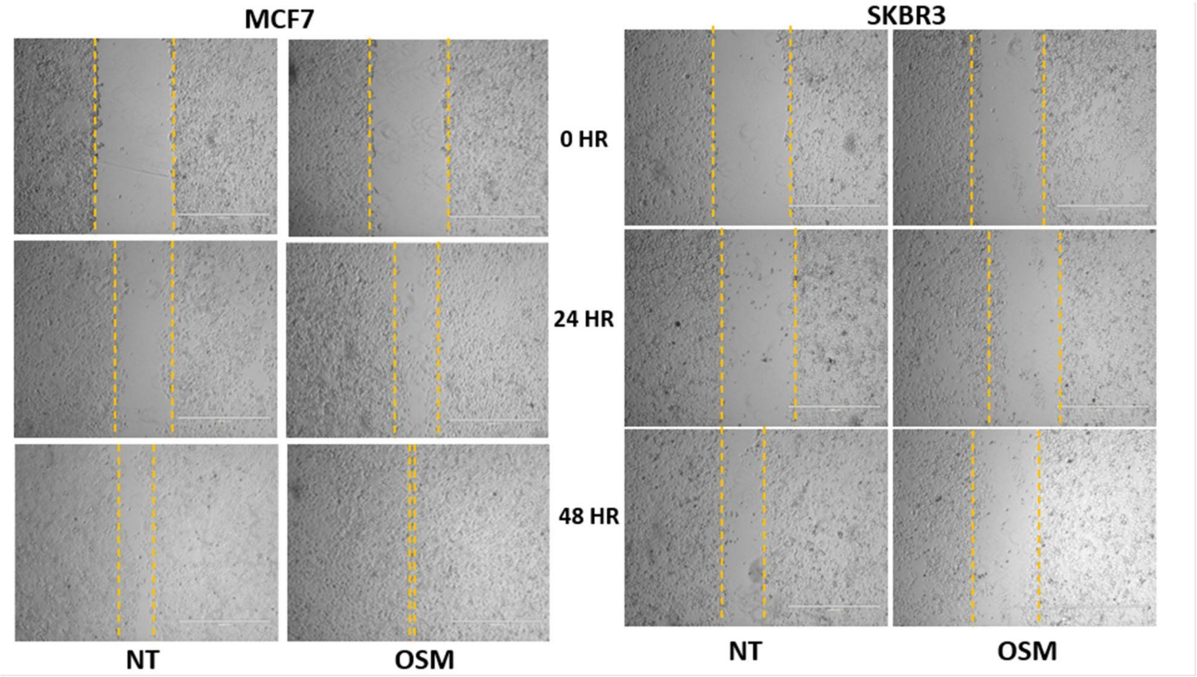

**Figure S4. OSM promotes cell migration in MCF7 cells but not in SKBR3.**

Representative images of wound healing assay of MCF7 and SKBR3 cells treated with or without OSM. Images taken at 0, 24, and 48 hr using a EVOS FL microscope at 10X magnification.

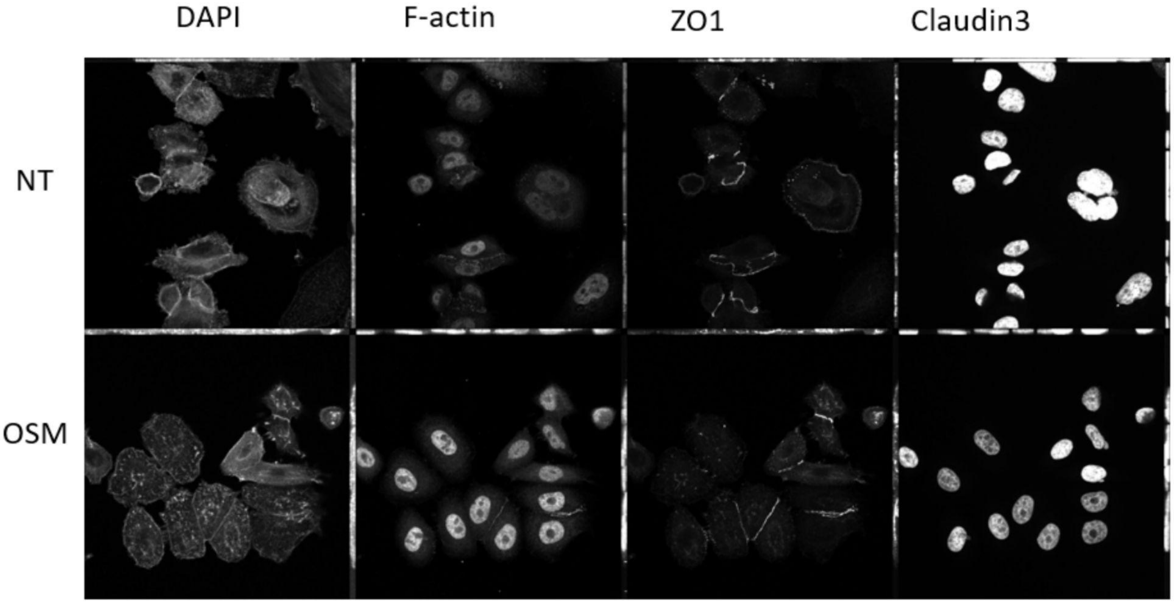


**Figure S5. OSM does not cause the same morphological differences in SKBR3 cells.**

Representative Z-stacks of SKBR3 cells treated with or without OSM. Images taken at 24hr using an Zeiss LSM900 using 42X magnification objective.

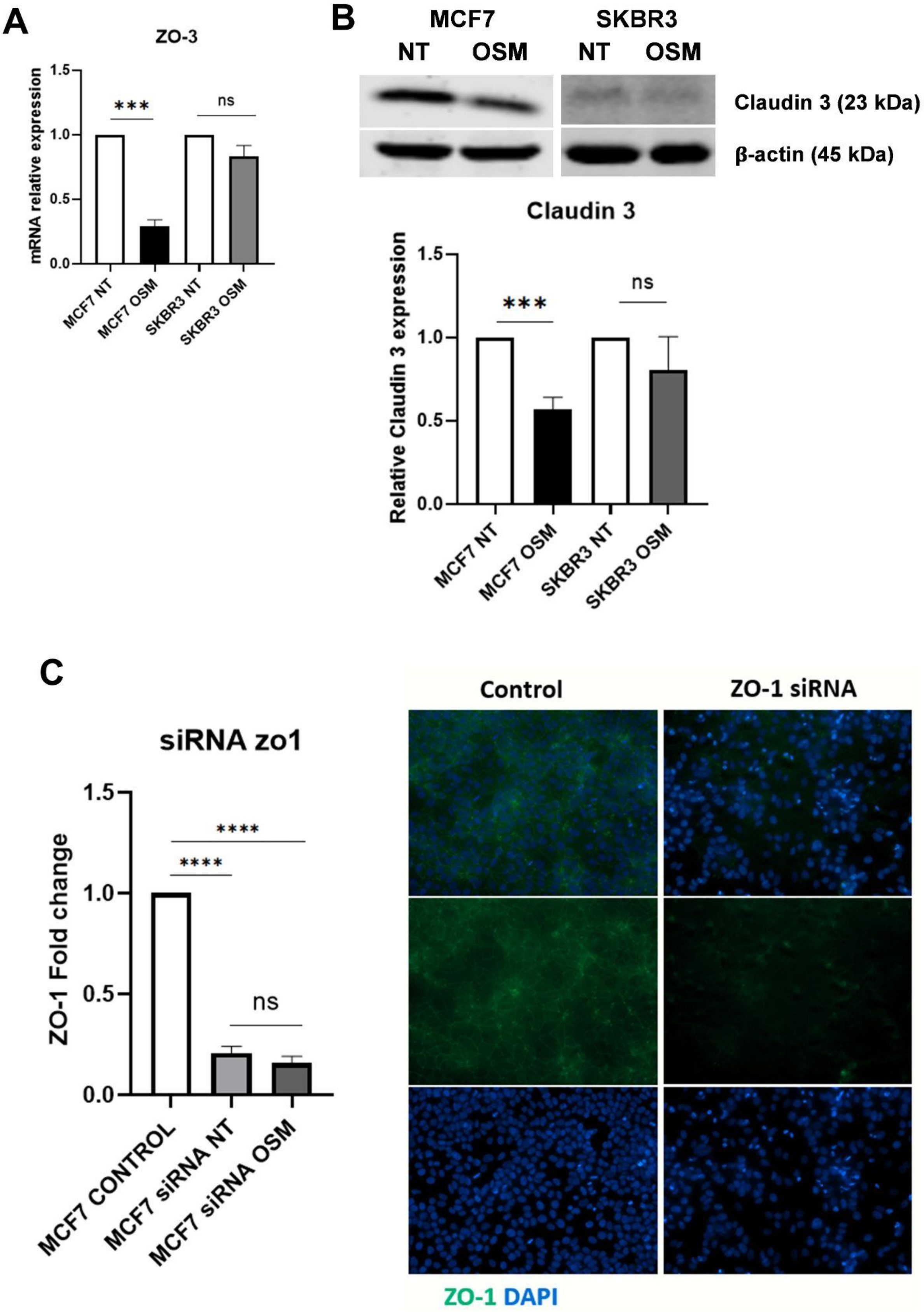

A
ZO-3
mRNA relative expression
1.5
1.0
0.5
0.0
***
ns
MCF7 NT
MCF7 OSM
SKBR3 NT
SKBR3 OSM
B
MCF7
SKBR3
NT
OSM
NT
OSM
Claudin 3 (23 kDa)
β-actin (45 kDa)
Claudin 3
Relative Claudin 3 expression
1.5
1.0
0.5
0.0
***
ns
MCF7 NT
MCF7 OSM
SKBR3 NT
SKBR3 OSM
C
siRNA zo1
ZO-1 Fold change
1.5
1.0
0.5
0.0
****
****
ns
MCF7 CONTROL
MCF7 siRNA NT
MCF7 siRNA OSM
Control
ZO-1 siRNA
ZO-1 DAPI

**Figure S6. OSM downregulates tight junction proteins in MCF7 cells.**

**S6A.** qRT-PCR analysis of MCF7 and SKBR3 breast cancer cells post 24-hour treatment of OSM shows significant downregulation of tight junction proteins claudin 3, ZO1, and ZO3 to a greater extent in HER2-. **S6B.** Immunoblot showing Claudin-3 levels in MCF 7 cells after 24 hours of OSM treatment**. S6C.** RT-qPCR results for ZO-1 levels in MCF7 48 hr after treatment with or without ZO-1 siRNA, and followed by 24 hours of OSM. immunofluorescence images showing levels of ZO-1 protein in MCF7 before and after ZO-siRNA for 48 hrs. Images taken with a 20X magnification and counterstained with DAPI. Data are represented as the mean +/- SD from three biological replicates. Results were analyzed by one-way ANOVA with Tukey multiple comparisons tests. NS, $P>0.05$; *, $P<0.05$; **, $P<0.01$; ***, $P<0.001$

**A**

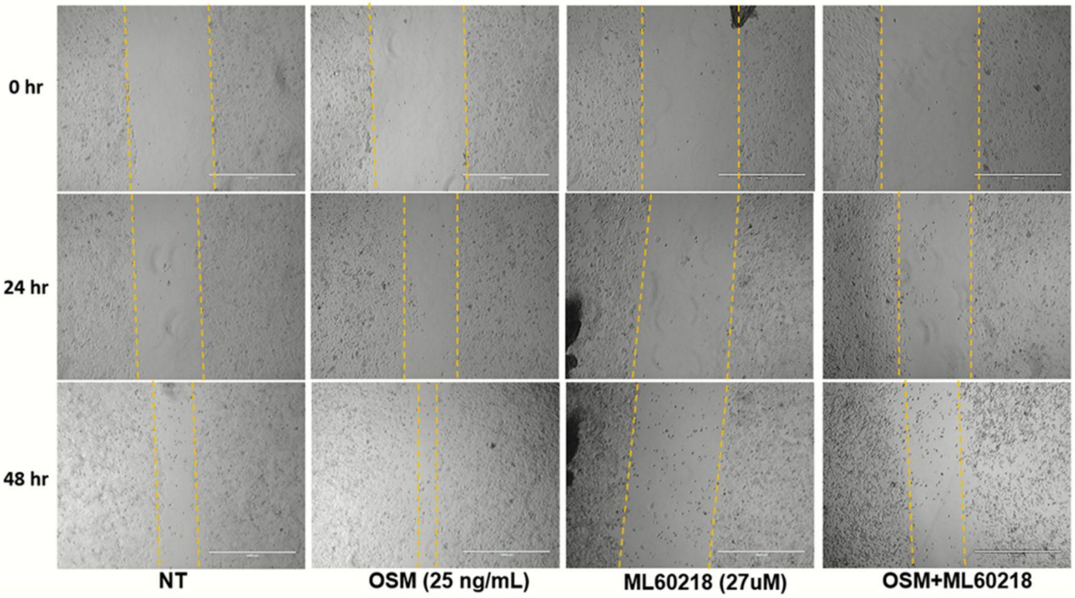


**B**

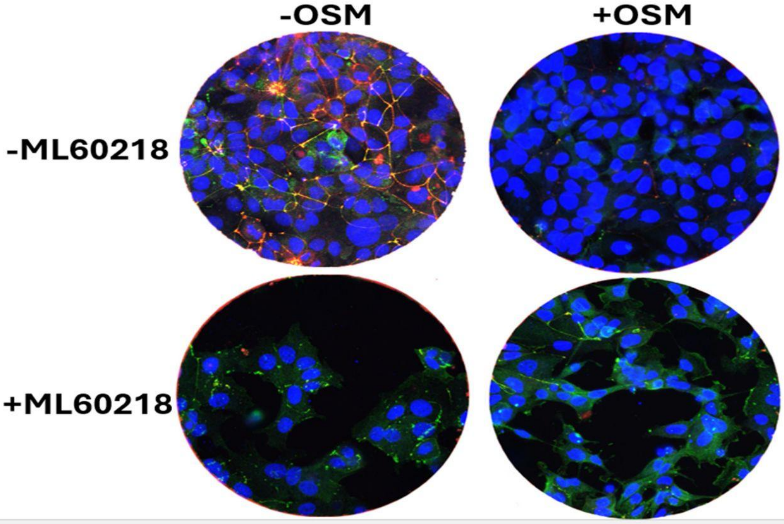

**Figure S7. Inhibition of RNApol III inhibits migration and counteracts OSM stimulation.**

**S7A.** Representative images of scratch assays showing cell migration at 0, 24, and 48 hrs in MCF7 cells, untreated, treated with or without ML-60218, and with or without OSM treatment **S7B.** Representative immunofluorescence images of untreated, ML-60218-treated, and/or OSM-treated cells fixed after 48 hours of electrical wounding.

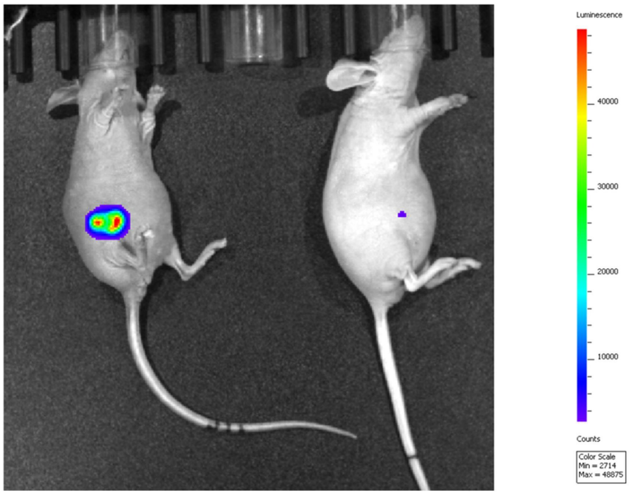


**Figure S8. Tumor volume and luminescence is higher in mice injected with OSM overexpressing cells.**

In Vivo Imagin System (IVIS) image comparing the bioluminescence of MCF7-luc-rhOSM (left) and MCF7-luv-EV (right) cells injected into mice after 32 days.

### Bibliography


1. GEPIA 2. http://gepia2.cancer-pku.cn/

2. UALCAN. https://ualcan.path.uab.edu/cgi-bin/ualcan-res.pl

11. R: The R Project for Statistical Computing. https://www.r-project.org/

12. Posit | Data Science Platform for Enterprise Teams. https://posit.co/

13. Wickham H, Averick M, Bryan J, et al. Welcome to the Tidyverse. *J Open Source Softw*. 2019;4(43):1686. doi:10.21105/joss.01686
